# Benchmarking DNA sequence models on molecular features underlying enhancer–promoter communication

**DOI:** 10.64898/2026.12.06.771727

**Authors:** Simon K. Pritchard, Maya U. Sheth, Andreas R. Gschwind, Yingxuan Tan, Anshul Kundaje, Jesse M. Engreitz

## Abstract

Long-context DNA sequence models show promise at linking distal regulatory variants and enhancers to target genes. However, datasets to benchmark these capabilities are limited, and it is unclear how well these models learn molecular features known to govern enhancer–promoter communication. Here, we use newly emerging genomic perturbation datasets to evaluate the ability of recent DNA sequence models such as AlphaGenome 1, AlphaGenome 2, and Cerberus to predict the effects of distal variants and elements on gene expression, as well as key intermediate molecular features. Evaluated against CRISPR datasets of distal elements, both AlphaGenome models significantly outperformed simpler models in K562 cells, a cell line that is heavily represented in the models’ training data, but the difference was significant only for AlphaGenome 2 in another CRISPRi dataset from other cell types. In CRISPR prime editing datasets measuring sequence edits or deletions, sequence model predictions of distal edits showed low concordance with measured effects on expression. Examining underlying molecular parameters, AlphaGenome 1 performed better at predicting enhancer activity and basal promoter activity than promoter responsiveness and CTCF-mediated gene expression. Together, these results suggest that predicting distal regulatory effects requires more than longer sequence context: models must also learn how the sequences in and around enhancers and promoters encode key regulatory parameters. We propose that mechanism-focused benchmarks, such as those presented here, will help to evaluate model performance, interpret model reasoning, and identify opportunities for improvement.

## Introduction

Most genetic variants associated with complex diseases lie outside protein-coding regions, and many act through enhancers that regulate specific genes in specific cell types^1,2^. Interpreting these variants requires knowing which genes each enhancer regulates and by how much, which in turn depends on the molecular rules of enhancer–promoter communication^3–5^. Key molecular features underlying such enhancer–promoter regulatory interactions include enhancer activity^2,6–8^, 3D enhancer–promoter contact frequency^9–12^, and the intrinsic responsiveness of a promoter to enhancers^4,13–15^. These features together can be combined in simple predictive models such as ABC and ENCODE-rE2G^1,2^, and several of these features have been directly shown to be affected by disease-associated variants^16–21^.

DNA sequence models have emerged as powerful tools for interpreting the functions of noncoding GWAS variants^22–24^ and nominating genetic diagnoses for rare disease patients^25,26^. These models, such as Enformer^27^, Borzoi^28^, AlphaGenome 1^26^, Cerberus^29^, AlphaGenome 2^30^ and others^31–33^, predict genomic signals directly from DNA sequence, with context windows up to 1 Mb, long enough to, in principle, interpret distal variants. Earlier sequence models struggled to predict distal regulation^1,34,35^, but AlphaGenome 1 (hereafter “AlphaGenome”) and other recent models have been reported to outperform simpler classifiers at linking enhancers to genes in K562 cells^26,29^.

Yet, key challenges remain in evaluating the accuracy of such sequence models^22^. In the context of predicting the effects of distal elements or variants, large benchmarking datasets are lacking. Many studies have overwhelmingly relied on CRISPRi datasets in K562 cells to evaluate model performance^26–28^, which are heavily represented in the ENCODE resource^36^ used to train sequence models. Benchmarks of distal regulation based on expression quantitative trait loci (eQTLs) have been limited by uncertainty in the causal variant or mechanism and the lack of good negative sets controlled for statistical power. Evaluations to date have highlighted limitations of DNA sequence models in predicting effects of distal variants on the basis of personalized gene expression prediction and CRISPR editing^34,37,38^. And, it remains unclear the extent to which sequence models have learned mechanistic representations of enhancer–promoter communication, such as enhancer activity, promoter responsiveness, or CTCF-mediated 3D contact. Accurate representation of such mechanisms may be crucial for predictions that fall outside endogenous-sequence space.

Here, we leverage emerging genomic perturbation datasets, and approaches developed by the ENCODE^39^ and IGVF^40^ Consortia, to evaluate sequence models on tasks that test this kind of mechanistic alignment: (1) linking distal elements or variants to effects on gene expression across cell types; and (2) predicting key intermediate parameters of enhancer–promoter communication such as enhancer activity, promoter activity, promoter responsiveness, and effects of CTCF sites. These analyses identify limitations in cell-type transfer and in predictions of intermediate molecular features, suggesting that current DNA sequence models, zero-shot, are not capturing key aspects of enhancer–promoter communication. Perturbation-based benchmarks spanning multiple layers of gene regulation will help to better understand and improve future sequence models.

## Results

### Benchmarking element–gene regulatory interactions

One key task of DNA sequence models is linking candidate enhancers to their target genes. Previous work has shown strong performance of AlphaGenome and other sequence models at predicting enhancer–gene regulatory interactions identified with CRISPR perturbations in K562 cells^2,12,41–43^, which are represented abundantly in these models’ training data ^26,29,30^. However, it remains unclear whether models can achieve similar performance in other cell types. To this end, we benchmarked DNA sequence model predictions against gold-standard CRISPRi perturbation data from four other cell types.

To evaluate sequence models on their ability to link enhancers to their target genes, we adapted two strategies for predicting effects of distal elements on gene expression: (1) an “RNA-gradient” method, in which we sum absolute gradient contributions of predicted target-gene expression at candidate loci (RNA-seq head; Supplementary Fig. S1b) and (2) a “permutation” method, in which we examine the impact on expression from dinucleotide-shuffling the element (Fig. 1a, Supplementary Fig. S1a). We leveraged the PyTorch port of AlphaGenome^44^, the Baskerville checkpoints of Cerberus^45^, and the AlphaGenome 2^30^ API; our scoring implementations agreed closely with published configurations (Supplementary Fig. S1e,g).

**Figure 1:**
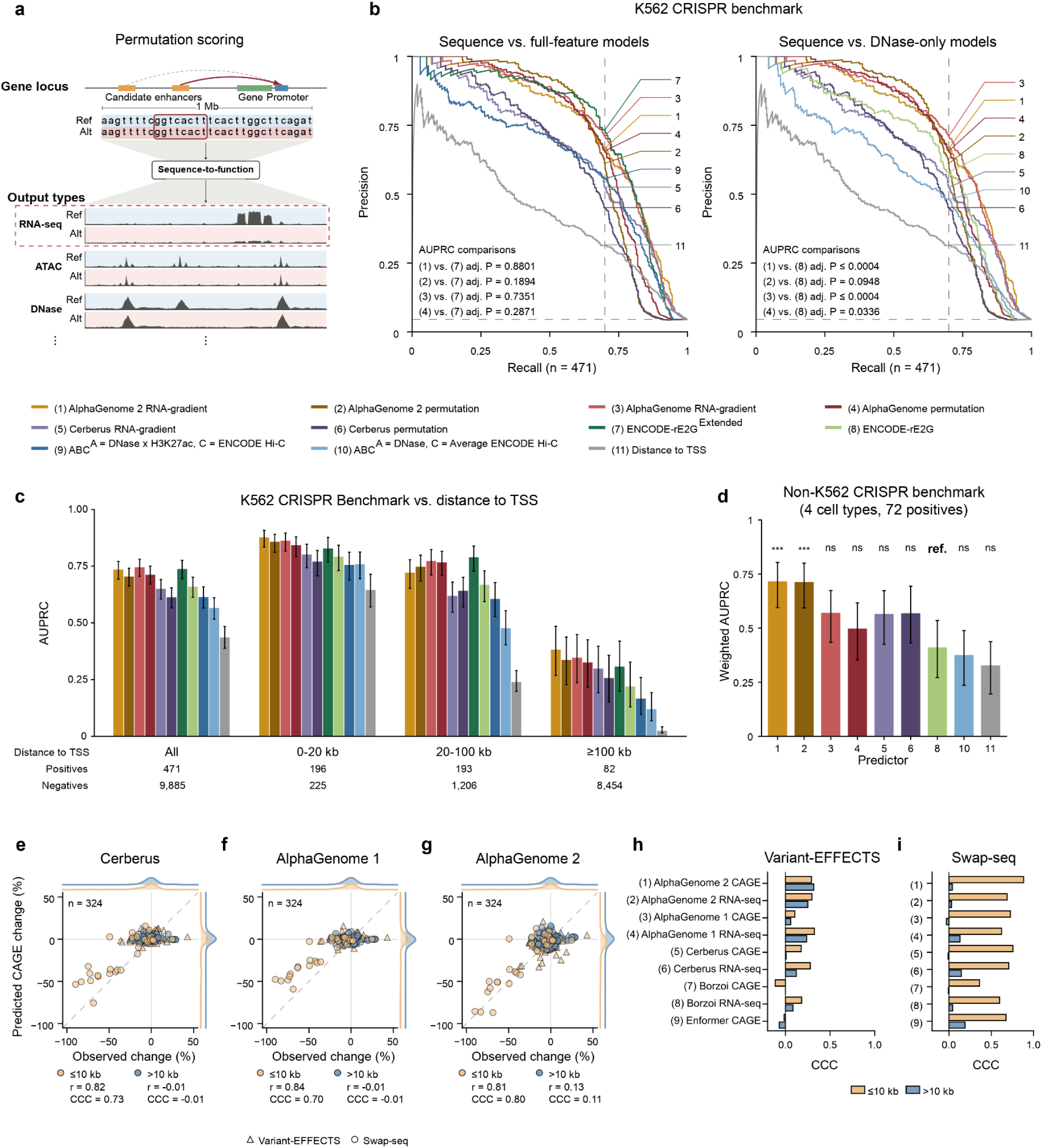
Benchmarking DNA sequence models as enhancer–gene linking predictors. **(a)** Permutation scoring compares predicted target gene RNA before and after shuffling a 2 kb region centered on the candidate enhancer. **(b)** Precision-recall curves for 10,356 CRISPR-tested enhancer–gene pairs in K562 (471 positives). Plots group predictors by experimental input requirements; numbers identify predictors. Vertical dashed line: 70% recall; horizontal dashed lines: positive fraction. **(c)** Area under the precision-recall curve (AUPRC) for the same pairs as **(b)**, pooled and grouped by distance between element and target gene transcription start site (TSS). Positive and negative counts shown below each group. Error bars indicate 95% confidence intervals estimated via bootstrap (10,000 iterations). **(d)** AUPRC weighted by the probability of each positive representing a direct effect for 2,460 CRISPR-tested pairs across GM12878, HCT116, Jurkat, and WTC11 cells. Error bars as in **(c)**. **(e–g)** Observed percent changes in *PPIF* expression in THP-1 cells versus changes predicted by **(e)** Cerberus, **(f)** AlphaGenome 1, and **(g)** AlphaGenome 2 in THP-1 CAGE predictions across proximal (≤10 kb to TSS) and distal edits. **(h)** Concordance correlation coefficients (CCC) for AlphaGenome, AlphaGenome 2, Cerberus, Borzoi, and Enformer on the set of edits from **(e–g)** tested by Variant-EFFECTS^35^. Yellow bars: proximal edits; blue bars: distal edits. CAGE predictions use THP-1 tracks; RNA-seq predictions use CD14-positive monocyte tracks. We report CCC because it accounts for differences in scale and offset, therefore reflecting whether predicted effect sizes match measured ones. **(i)** As **(h)**, but for edits tested by Swap-seq^37^.

As previously reported^26,30^, both AlphaGenome models performed well at predicting the results of CRISPRi perturbations to distal elements in K562 cells. Both AlphaGenome RNA-gradient scorers outperformed the DNase-only ENCODE-rE2G classifier (AUPRC = 0.745, 0.735 vs. 0.660 for AlphaGenome and AlphaGenome 2, respectively; *P* ≤ 0.0004 for both; Fig. 1b,c). However, in a more recent, smaller dataset of CRISPR perturbations in four non-K562 cell types (GM12878, HCT116, Jurkat, and WTC11), only AlphaGenome 2 significantly outperformed ENCODE-rE2G (AUPRC = 0.717 vs. 0.412; P ≤ 0.0004; Fig. 1d, Supplementary Fig. S1c,d).

### Benchmarking effects of regulatory variants with CRISPR prime editing

Beyond comparisons to epigenetic perturbations with CRISPR interference, we assessed concordance of model predictions with two recent studies conducting CRISPR prime editing of both proximal and distal cis-regulatory sequences. In principle, DNA sequence edit perturbations should better align with the predictive capabilities of DNA sequence models than CRISPRi perturbations. We collated expression measurements following 5–8 bp tiling edits to an enhancer or promoter^35^ and 50–250 bp deletions at candidate regulatory elements^37^ at the *PPIF* locus in THP-1 cells.

Combined across these datasets, DNA sequence models predicted effects of edits located within 10 kb of a gene’s transcription start site (TSS) reasonably well (for Cerberus, AlphaGenome, AlphaGenome 2, respectively (Fig. 1e–g): Pearson r = 0.82, 0.84, 0.81; concordance correlation coefficient (CCC)^46^ = 0.73, 0.70, 0.80). But, their predictions were poorly correlated with measured effects for distal edits (Pearson r = -0.01, -0.01, 0.13; CCC = -0.01, -0.01, 0.11; proximal vs. distal, P < 0.0001 for all models). Thus, the ability of sequence models to accurately isolate minimal or distal variant impacts remains limited (Fig. 1h,i).

### Comparing predictions to molecular features of enhancer–promoter communication

We next asked how sequence model predictions corresponded to intermediate molecular features relevant to enhancer–promoter communication. In developing the ENCODE-rE2G model, we previously showed that important predictive features included enhancer activity, 3D enhancer–promoter contact, and promoter class, approximated based on whether a gene has a uniform expression pattern across cell types^1^. To test AlphaGenome’s interpretation of these features versus ENCODE-rE2G (Fig. 2a,b), we compared feature separation between predicted positives and negatives by computing Cliff’s delta at approximately 70% recall per model (Methods). AlphaGenome shared 83.9% (255/304) of its recovered positives with DNase-only ENCODE-rE2G. Both ENCODE-rE2G models showed similar separations for each feature (Fig. 2c, Supplementary Fig. S2a). For example, positive element–gene pairs called by each model showed stronger 3D contact, stronger enhancer activity, and less frequently included ubiquitously expressed target genes (e.g., housekeeping genes). AlphaGenome, however, showed significantly weaker feature separation across all of ENCODE-rE2G’s eight input features (Fig. 2c, Supplementary Fig. S2a; P < 0.05). This finding suggests that AlphaGenome may be integrating sequence features more continuously, with feature separation closer to the ground truth CRISPR labels, while achieving similar overall performance (Fig. 1b-d).

**Figure 2:**
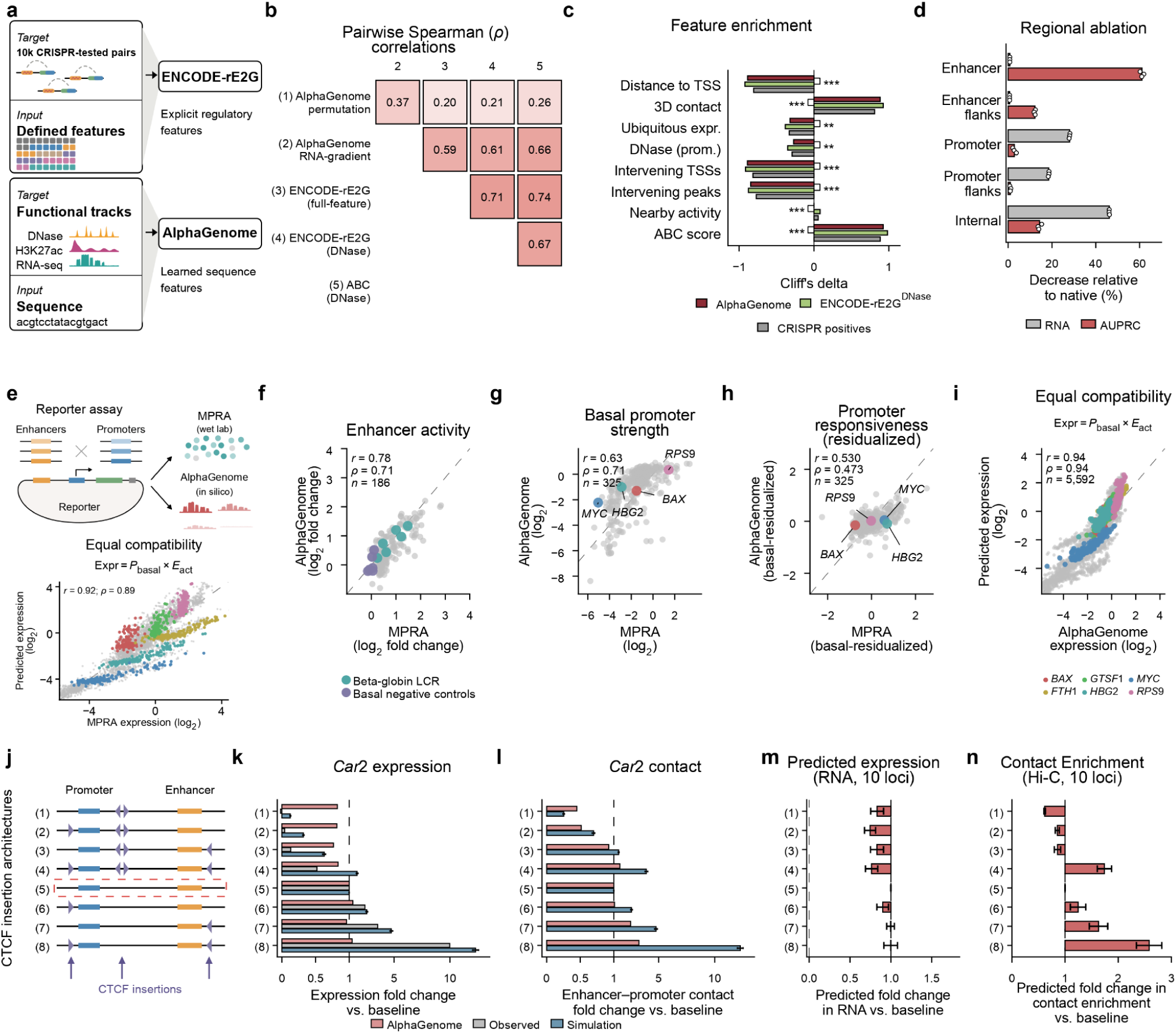
AlphaGenome predictions of regulatory mechanisms. **(a)** Model inputs and targets. **(b)** Pairwise Spearman correlation of enhancer–gene-linking scores between methods for all tested K562 CRISPR pairs scored by all models shown (9,053 tested pairs, 433 positives). **(c)** Cliff’s delta between predicted positive and negative enhancer–gene links for AlphaGenome (permutation method) and ENCODE-rE2G*^DNase^* at matched recall of 70%. Asterisks indicate between-model differences whose gene-bootstrap intervals exclude zero, without multiplicity adjustment at *P* < 0.05 (*), 0.01 (**), or 0.001 (***). **(d)** Relative decrease in predicted RNA-seq of target genes (grey) and E2G AUPRC (red) after regional dinucleotide shuffling, with target-gene exons protected, on 9,512 CRISPR-tested K562 element–gene pairs (387 positives). Promoters span 1 kb around the TSS; flanks extend 2 kb outside each feature. Bars: mean of three reference shuffles; dots: individual shuffles. AUPRC decreases are percentages of the native AlphaGenome permutation AUPRC (0.687). **(e)** Reporter assay design (top) and equal compatibility fit to MPRA expression from *Tan et al.*^15^ Colors indicate promoters; promoter-specific slopes motivate the responsiveness parameter (Supplementary Fig. S3d, e). **(f)** Enhancer activity derived from AlphaGenome predictions versus observed MPRA data^15^ (186 enhancer/library estimates). Dashed line indicates equality. **(g)** As in **(f)**, but for predicted versus observed promoter basal strength (325 promoter/library estimates). **(h)** As in **(f)**, but for predicted versus observed promoter responsiveness, residualized by basal strength (325 promoter/library estimates). **(i)** Equal compatibility expression model predictions based on in silico computed enhancer/promoter activity versus AlphaGenome-predicted expression. The six canonical promoter colors are those in **(e)**. **(j)** Schematic of CTCF insertion architectures at the *Car2* locus tested in *Földes et al.*^11^ **(k)** Fold-change in *Car2* expression normalized to the construct (5), the no-cassette control, for predictions by AlphaGenome (red), measured expression (grey), and expression simulated with a biophysical model of cohesin-mediated loop extrusion^11^ (blue). Simulation whiskers show 95% bootstrap intervals. Horizontal scale is compressed sixfold above 1. **(l)** As in **(k)**, but showing fold-change in 3D contact predicted by AlphaGenome (red) and simulated by a 1D biophysical model of cohesin-mediated loop extrusion^11^ (blue). **(m)** Mean fold-change in AlphaGenome-predicted K562 RNA expression for simulated cassette insertions at ten loci with CRISPR-positive enhancer–gene pairs, relative to matched no-cassette controls. RNA tracks match strands of the target gene. Error bars: standard error of the mean across loci. **(n)** As in **(m)**, but showing the mean fold change in predicted contact enrichment for simulated cassette insertions at the same ten K562 loci in native backgrounds, relative to matched no-cassette controls; predicted HCT116 contact used as a proxy.

Broad categories of sequence regions that could be important for predictions are the enhancer sequence itself, promoter sequence, the immediate vicinities (<2 kb) around the enhancer and promoter, and the remaining intervening sequences. To explore which of these regions affect AlphaGenome predictions of element–gene regulatory interactions, we performed dinucleotide shuffles across each of these regions for all eligible CRISPR-tested element–gene pairs, then scored each pair with the permutation method to test the sequence ablation’s impact on predictive performance (Fig. 2d, Supplementary Fig. S2b, c). Predictive accuracy depended most on the enhancer sequence, followed by the sequence between the enhancer and promoter, followed by enhancer flanks. The promoter and promoter-flanking sequences had minimal contributions to ranking performance. We conducted further tests in which we shuffled specific categories of genomic elements within each region and found ablations of CTCF motifs in all regions (enhancer and promoter proximal, full intervening span) had consistent but subtle deleterious impacts on predictive accuracy beyond normalized background shuffles (Supplementary Fig. S2d,e).

These observations support the idea that AlphaGenome may (1) learn more continuous features of sequence that place less emphasis on exact base pairs than the experimentally curated features of ENCODE-rE2G and (2) underestimate attribution in discrete sequence variants affecting regulatory activity, in line with prior findings^38^.

### Benchmarking predictions of enhancer activity, promoter activity, and promoter responsiveness

We then interrogated the ability of AlphaGenome to capture key determinants of enhancer–promoter communication. To do so, we compared model predictions to measurements from a recent massively parallel reporter assay (MPRA)-based study that quantified enhancer activity, basal promoter activity, and promoter responsiveness to enhancers using combinations of 301 promoters and 171 enhancers^15^ (Methods, Fig. 2e).

We used AlphaGenome to predict RNA expression from the same reporter sequences embedded in a gene desert, and computed the RNA-seq sum over reporter exons and barcode sequence portions. Expression measurements in the study for an enhancer–promoter pair (*e,p*) are well-described by adding a promoter-specific responsiveness parameter as *Exp*(*e*, *p*) = *p_basal_* · *e_activity_ ^p_resp_^* and not by a linear equal compatibility model, *Exp*(*e*, *p*) = *p_basal_* · *e_activity_*. Promoter responsiveness was inversely correlated with basal strength (Supplementary Fig. S3c,m) and was altered in response to mutations to specific DNA motifs^15^. We used the same formula above to infer basal promoter strength, enhancer activity, and promoter responsiveness for each sequence.

Overall, predicted expression correlated with measured expression (r = 0.77; Supplementary Fig. S3b), and inferred enhancer and promoter activities also correlated reasonably well (r = 0.78 and 0.63, respectively; Fig. 2f, g). However, promoter responsiveness derived from AlphaGenome predictions correlated less well with the experimental value, particularly when accounting for the underlying correlation with basal promoter strength (r = 0.53 for basal-adjusted responsiveness; Fig. 2h). The predicted values agreed with observed results that promoter responsiveness tends to be lower for housekeeping genes than for non-housekeeping genes (Supplementary Fig. S3p), and captured correlations between the presence of certain motifs and responsiveness values (Supplementary Fig. S3q). However, promoter responsiveness inferred from model predictions did not resolve observed linearities that would imply a promoter-specific responsiveness parameter, suggesting that AlphaGenome down-weights the effect of responsiveness in determining enhancer–gene regulation (Fig. 2e,i; Supplementary Fig. S3d–i). We also tested AlphaGenome 2’s predictions for the MPRA constructs and observed the same failure to recover the promoter responsiveness parameter (Supplementary Fig. S5e-l).

We conducted similar analyses in a genomic context: at native loci containing regulatory interactions we had previously tested with CRISPRi, we replaced the host promoter with each assayed promoter and paired it with its native focal enhancer (Supplementary Fig. S3a). AlphaGenome performed worse at recovering enhancer activity (r = 0.63, Supplementary Fig. S3j) and mean basal strength across loci (r = 0.38, Supplementary Fig. S3k,n), and in predicting promoter responsiveness (r = 0.51, Supplementary Fig. S3l). The basal expression of promoters across loci depended more on locus than promoter (Supplementary Fig. S3k,n,o).

Collectively, these analyses suggest that AlphaGenome is able to predict the activities of individual enhancers and promoters with reasonable accuracy, but it does not capture the nonlinear responses of different promoters to enhancers observed in experimental contexts.

### Benchmarking effects of CTCF insertions on enhancer–mediated gene expression

Finally, we explored whether AlphaGenome predicts the effects of synthetic insertions of CTCF motifs on enhancer–promoter regulation. A recent study^11^ engineered the mouse *Car2* locus to depend on an enhancer approximately 160 kb away and tested eight combinations of CTCF cassette insertions at different positions (Fig. 2j; Supplementary Fig. S4a). CTCF sites between enhancer and promoter decreased expression, and sites flanking the enhancer and promoter partially restored it — or, without internal sites, increased it above baseline (Fig. 2k).

While AlphaGenome predicted a slight decrease in gene expression upon insertion of the internal CTCF motifs, it did not reproduce the rescue with flanking CTCF motifs, nor did it show the observed increases in expression upon insertions of CTCF sites in the absence of internal CTCF insertions (Fig. 2k). Interestingly, AlphaGenome correctly predicted changes in 3D contact corresponding to the observed effects on gene expression, although these changes were lower in magnitude compared to changes in contact estimated from running the study’s 1D biophysical simulation of cohesin loop extrusion (Fig. 2l).

We tested how predictions changed in response to CTCF motif insertions more broadly by selecting ten additional, long-range CRISPRi-validated enhancer–gene pairs and inserting strong CTCF cassettes internally or flanking the enhancer or promoter. AlphaGenome generally predicted directionally correct changes in 3D contact upon CTCF insertion, but variable, and often small, changes in predicted RNA expression (Fig. 2m,n; Supplementary Fig. S4b,c). We repeated both the *Car2* and expanded locus predictions with AlphaGenome 2 and observed the same trends, with only marginal improvement toward the observed expression (Supplementary Fig. S5m–q).

Together, these results suggest that AlphaGenome captures some of the molecular logic of how CTCF sites influence 3D contacts, but key gaps remain in propagating these results to downstream predictions in line with understood mechanisms of cohesin-mediated gene expression.

## Discussion

DNA sequence models have made breakthroughs in many areas of genome biology^23,24,47^. Though already useful, they are far from perfect. Understanding their limitations is important for interpreting predictions of current models, understanding the contexts in which they can be applied, learning the biological principles they encode, and building better models in the future. Here, we expand the panel of benchmarks to evaluate predictions of the effects of isogenic CRISPR edits and alignment with molecular features known to govern distal enhancer–promoter communication.

Building on previous studies, we observed the limitations of sequence models in predicting the effects of distal variants^34,35,37,38,48^, with decaying performance in non-K562 cells and virtually uncorrelated predictions with measured effects for smaller and more distal perturbations. Specifically, while recent DNA sequence models have shown competitive performance to simpler supervised classifiers at linking enhancers to their target genes in K562 cells, they tended not to show significantly higher performance in cell types less abundant in their training data^49^. In testing CRISPR prime-edited substitutions and deletions in regulatory elements, predicted effects for large, proximal variants had high concordance with measured effects, but systematically underpredicted responses to edits located more than 10 kb away, or small in size (5-8 bp).

While the function of native genomic sequence can be predicted from features that co-occur in the genome, designed perturbations separate those features and can therefore test whether a model has learned the underlying mechanisms. When benchmarked against experimental datasets that perturb parameters of enhancer–promoter communication, AlphaGenome’s predictions did not align with some key molecular mechanisms. When testing AlphaGenome against an enhancer-by-promoter MPRA^15^, the predicted expression values did not capture an independent promoter-responsiveness parameter required to accurately describe the observed data, though enhancer and basal promoter strength were fairly accurate. Furthermore, AlphaGenome predicted directionally correct effects on 3D contact in response to insertion of CTCF sites, but did not propagate effects on contact to predict the observed changes in gene expression. Collectively, these results demonstrate the importance of using mechanism-focused perturbation datasets to ensure that models encode a coherent representation of gene regulation^50^.

The evaluations we present here are limited, and highlight directions for further experimental and modeling work. Due to the challenges of deriving interpretability and feature importance from complex deep learning architectures, it is difficult to directly understand the mechanisms of these mismatches with understood regulatory dynamics. Our benchmarks also cover only a limited set of cell types and regulatory contexts: the distal variants were all experimentally characterized in THP-1 monocytes and with effects measured on a single gene, *PPIF*; and the CTCF insertions were only tested at a single locus.

Beyond testing whether models capture known regulatory mechanisms, two major bottlenecks limit the modeling of enhancer–gene interactions: few long-range interactions have been experimentally validated, and validated interactions exist for only a handful of cell types. These gaps limit both the data available to train models and the statistical power to evaluate patterns in their performance. Similarly, measured effects of distal variants are available for only a few loci and cell types, so it remains unclear whether the model failures we observed are specific to these settings or reflect more general limitations. Additional CRISPRi and prime editing data across diverse genomic and cellular contexts, especially data designed to test specific regulatory mechanisms, will be critical for training and evaluating future models and for establishing how broadly these limitations apply.

DNA sequence models represent an invaluable resource for biological discovery. But, in trying to prioritize and act on predictions about disease-associated variants, we need to understand how a variant changes the expression of the target gene, how that difference in expression alters a cellular program, and how this impacts downstream human phenotypes^5^. Models such as AlphaGenome can supply regulatory predictions where measurements are sparse, but errors in the magnitude or direction of an expression change or in a promoter’s response would carry uncertainty into subsequent estimates of gene effects on traits. As sequence models progress in their ability to accurately learn a mechanistically complete framework of gene regulation, their ability to generalize to unseen contexts and generate accurate, clinically relevant predictions will improve.

In summary, we propose that mechanism-focused benchmarks, such as those presented here, will help to evaluate model performance, interpret model reasoning, and identify opportunities for improvement.

## Methods

### M1. Reference data and AlphaGenome inference

Human sequences were obtained from GRCh38, with gene coordinates and exon annotations from GENCODE v46^51^. Ensembl gene IDs were matched after removing version suffixes, and genomic intervals were represented using 0-based, half-open coordinates. The mouse *Car2* experiments used mm10 and RefSeq transcript NM_009801.5. Software versions are provided in Table S1; reference accessions and data sources are provided in Table S2.

### M2a. AlphaGenome inference requirements

The PyTorch implementation of the pretrained AlphaGenome model was used with the all-folds checkpoint, without further training on the CRISPRi benchmark^26^. Cell-type outputs were selected using the accompanying track metadata. For strand-aware RNA scoring, unstranded tracks and those stranded tracks matching the target gene were retained. Track indices below are zero-based within the indicated species and output head.

Sequences were one-hot encoded before inference. Inputs extending beyond a chromosome boundary were padded with N bases on the corresponding side, with exon masks shifted to preserve their alignment to the extracted sequence. Predicted RNA was summed over the target exon union at 1 bp resolution, counting overlapping exons once. We retained successfully computed zero scores. In the primary CRISPRi benchmark, each predictor received a score of zero for any valid benchmark pair it could not score (M4). Comparisons of scoring configurations used the pairwise eligibility criteria in M2b and M2c.

Permutation inference up to 1 Mb used a single NVIDIA H100 (80 GB) or H200 (141 GB), with 64 GB host RAM and up to two shuffled sequences per batch. A representative ten-shuffle run over the 10,356-pair K562 input used approximately 16 allocated GPU-hours, including preemption and restart overhead. Dual-window 1 Mb RNA-gradient scoring used an H200 with gradient checkpointing and 64 GB host RAM. A complete, uninterrupted gradient run over the same input took 5.4 hours, including 4.1 hours of gradient scoring across 2,111 genes. Runtime depended on context length and the number of distinct target genes.

### M2b. AlphaGenome permutation scoring

Enhancer permutation was used to estimate how much predicted target gene expression depended on the candidate enhancer sequence (Fig. 1a; Fig. S1a). A 2 kb interval centered on the enhancer midpoint was shuffled while preserving dinucleotide composition, allowing its sequence organization to be disrupted within an otherwise unchanged genomic context. Each pair was scored using ten shuffles and random seed 42. This provided an in silico perturbation with the intent of mimicking the effect of CRISPRi.

For each selected RNA track *t*, let *R_t_* denote the reference exon sum and *A_kt_* the exon sum after shuffle *k*. With *k* = 10 shuffles, selected track set *T*, and ∊ = 10^−8^, the permutation score was defined as the negative mean log fold change:

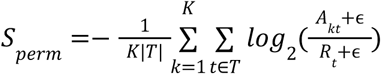

A positive score indicates that disrupting the candidate element reduced predicted RNA (the expected direction of effect for an enhancer). Tracks and shuffles contributed equally. The main K562 CRISPR benchmark used the unstranded PolyA+ RNA-seq output, track 571. Scoring on the non-K562 CRISPR benchmark used the corresponding cell-type outputs: GM12878 (track 573), HCT116 (track 577), Jurkat (track 566), and WTC11 (track 586).

Centering every input on the candidate enhancer limits the distance over which the full target gene can be accommodated. The main inputs were therefore centered between the candidate enhancer midpoint and the midpoint of the annotated gene body. The smallest supported window containing the candidate enhancer midpoint and all annotated gene exons, with at least 5 kb to either window edge, was selected from 131,072, 262,144, 524,288, and 1,048,576 bp. Coverage consequently depended on both candidate enhancer–gene separation and gene span.

This placement was compared with candidate enhancer-centered inputs^26^ using 6,513 eligible pairs scoreable under both placements (Fig. S1e). To examine the dependence of scores on available context, fixed 131,072; 262,144; and 524,288 bp inputs were also compared with a fixed 1,048,576 bp reference (Fig. S1f). These comparisons retained the same perturbation and RNA readout and used separate pairwise intersections of 1,720; 3,518; and 6,371 scoreable pairs, respectively. The benchmark’s promoter/exon-overlap exclusion was not applied to these window-length comparisons. Agreement was described by Spearman correlation and ordinary least-squares fits with an intercept, without significance testing.

### M2c. AlphaGenome RNA-gradient scoring

RNA-gradient scoring measured the sensitivity of predicted target-gene RNA to the input sequence (Fig. S1b), following the attribution approach used for AlphaGenome^26^. Unlike the permutation method, RNA-gradient scoring used all available RNA tracks for the matched ontology, subject to strand filtering:

| Cell type | Ontology | Plus-strand | Minus-strand | Unstranded |
|---|---|---|---|---|
| K562 | EFO:0002067 | 119, 120 | 390, 391 | 571 |
| GM12878 | EFO:0002784 | 132, 133 | 403, 404 | 573 |
| HCT116 | EFO:0002824 | 136 | 407 | 577 |
| Jurkat | EFO:0007045 |  |  | 566 |
| WTC11 | EFO:0009747 | 160 | 431 | 586 |

Tracks 120, 133, 136, 160, 391, 404, 407, 431, and 586 are total RNA-seq; the remaining tracks are polyA+ RNA-seq.

The RNA outputs were first reduced to a scalar representing the target gene. Let *X* be the one-hot sequence of length *L*, *f_it_*(*X*) the predicted RNA at position *i* in track *t*, and *E* the target exon union. Using the strand-matched track set *T* and ∊ = 10^−8^, the scalar was the track-mean log exon sum:

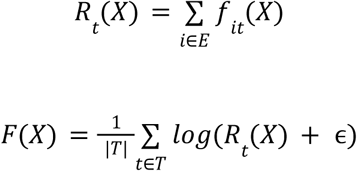

This scalar was then differentiated with respect to the sequence. Multiplication by the one-hot input retained the contribution of the observed nucleotide at each position. For nucleotide channel *b*, the absolute contribution at position *i* was

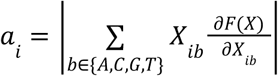

To emphasize contributions near the candidate enhancer, these values were averaged over a 2,400 bp interval centered on its midpoint *m*. Let *I_m_* contain the integer positions from *m* − 1200 through *m* + 1199, and let σ = 300 bp. Gaussian weights were normalized within this interval:

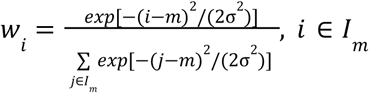

The candidate enhancer’s contribution was expressed relative to the mean contribution across the full input window. With ∊ = 10^−10^ added for numerical stability, the window-specific score was

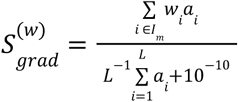

The main analysis used two 1,048,576 bp windows per gene to extend coverage on either side. One placed the gene near the right edge, retaining 5 kb beyond its right boundary; the other placed it near the left edge, retaining 5 kb beyond its left boundary. A candidate enhancer was eligible only when its full interval and Gaussian scoring interval lay within the extracted genomic sequence. Genes too long to fit with the required padding used a gene-centered window.

Each eligible window was normalized separately. For a pair with eligible window set *W*, the final score was their mean:

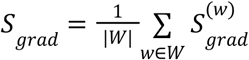

K562 scoring used tracks 119, 120, and 571 for plus-strand genes and tracks 390, 391, and 571 for minus-strand genes. Dual-window scores were compared with those from a single gene-centered window on 6,653 eligible pairs (Fig. S1g). Shorter dual windows of 131,072, 262,144, and 524,288 bp were compared with the 1,048,576 bp dual-window reference on separate pairwise intersections of 1,950, 3,736, and 6,503 scoreable pairs (Fig. S1h). The scalar and normalization were unchanged. As for permutation scoring, window-length comparisons did not apply the benchmark’s promoter/exon-overlap exclusion, and agreement was summarized by Spearman correlation and ordinary least-squares fits with an intercept.

### M3. Cerberus scoring of enhancer–gene interactions

Cerberus^29^ was used to generate permutation and RNA-gradient scores following the AlphaGenome scoring methods described above. The pretrained model was run using Baskerville with the eight released checkpoints, f0c0–f7c0, without further training on the CRISPR benchmark. Inputs contained 786,432 bp, and predicted RNA was returned in 32 bp bins spanning the input. Inference used the forward sequence orientation without shifts or reverse-complement averaging. Reference sequences and exon annotations were the same as for AlphaGenome.

Before exon aggregation, the model’s summed-square root output transformation was inverted using the scale supplied for each track. Predicted RNA was summed over the target exon union, weighting each bin by the fraction of its 32 bp overlapping an exon and counting overlapping exons once. This assumed constant coverage density within each bin. Stranded tracks matching the target gene and unstranded tracks were selected by cell type and assay. Predictions were averaged across member files within each experiment and then across experiments within each assay-and-strand category. The selected categories were:

| Cell Type | RNA-gradient categories | Permutation category |
|---|---|---|
| K562 | Gene-strand polyA+, gene-strand total RNA, unstranded polyA+ | Unstranded polyA+ |
| GM12878 | Gene-strand polyA+, gene-strand total RNA, unstranded polyA+ | Unstranded polyA+ |
| HCT116 | Gene-strand total RNA, unstranded polyA+ | Unstranded polyA+ |
| Jurkat | Unstranded polyA+ | Unstranded polyA+ |
| WTC11 | Gene-strand total RNA, summed-strand total RNA | Summed-strand total RNA |

Cerberus did not provide an untreated native unstranded WTC11 RNA output. Paired strand outputs from experiment ENCSR450EXF were therefore summed within each library before averaging, providing a proxy for unstranded total RNA. Selected track indices are provided in Table S3 and ENCODE accessions in Table S2.

For RNA-gradient scoring, exon sums were first averaged across the eight checkpoints within each category. The scalar was the mean log exon sum across categories, with ɛ = 10^−8^ added before taking the logarithm. Differentiating this scalar with respect to the one-hot sequence produced a gradient for each input base and nucleotide channel, despite the 32 bp output resolution. Signed checkpoint contributions were combined before taking the absolute channel sum of input times gradient. Gaussian weighting, whole-window normalization, and averaging across eligible windows followed the AlphaGenome method. The two gene-edge windows retained 5 kb padding but used the fixed 786,432 bp context. Genes too long to fit with this padding used a gene-centered window, with only exonic sequence inside the window contributing to the RNA target.

Permutation inputs were centered between the candidate enhancer midpoint and the midpoint of the annotated gene body. The candidate enhancer midpoint and all annotated gene exons were required to lie at least 5 kb inside the fixed 786,432 bp context. Ten 2 kb dinucleotide shuffles were generated using the same algorithm and settings as for AlphaGenome, with seed 42. These shuffles were generated independently from the AlphaGenome permutation scoring and were shared across all eight Cerberus checkpoints. Reference and shuffled exon sums were averaged across checkpoints before calculating log fold changes. The permutation score was the negative log fold change across ten shuffles of 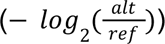, so positive scores indicated reduced predicted RNA after candidate enhancer disruption.

### M4. Additional predictors and CRISPR benchmarking

AlphaGenome and Cerberus were compared with ENCODE-rE2G, Activity-by-Contact (ABC), and distance to the target transcription start site^1,8^ (Fig. 1b-d). K562 ENCODE-rE2G*^Extended^* and DNase-only ENCODE-rE2G predictions were generated by leave-one-chromosome-out cross-validation. ABC*^A= DNase^ ^x^ ^H3K^*^27a^*^c, C= ENCODE^ ^Hi-C^* used DNase and H3K27ac to estimate enhancer activity and K562 ENCODE Hi-C to estimate contact frequency; ABC*^A=DNase, C= Average^ ^Hi-C^* used DNase activity and a tissue-averaged ENCODE Hi-C for contact. The distance baseline was the negative absolute distance to the target TSS. Prediction sources are listed in Table S2.

The K562 benchmark contained 10,356 CRISPR-tested candidate enhancer–gene pairs, including 471 positives with significant decreases in target gene expression after perturbation^1^. The published benchmark eligibility criteria were applied, including exclusion of promoter/exon-overlapping tests using the benchmark gene annotations^1^. AlphaGenome and Cerberus predictions were matched by tested enhancer coordinates and target gene. ABC and ENCODE-rE2G predictions followed the published predictor-specific overlap and aggregation rules. For each element–gene pair we summed ABC scores and averaged ENCODE-rE2G scores for overlapping elements.

We evaluated all 11 predictors on the 10,356 valid K562 enhancer–gene pairs (471 positives) and all nine available predictors on 2,460 pairs (72 positives) pooled across GM12878, HCT116, Jurkat, and WTC11. Each predictor received a score of zero for pairs outside its sequence context or otherwise ineligible for scoring. AUPRC was calculated overall and at absolute enhancer-to-TSS distances of <20 kb, 20 to <100 kb, and ≥100 kb. Published direct-effect weights were applied to both classes in the held-out cells.^1^ Tables S4 and S5 used the same cohorts and scores as Figure 1.

Unweighted precision-recall curves were computed with ROCR. For AUPRC, precision-recall curves were generated with yardstick, their first and last points were excluded, and trapezoidal integration was performed with caTools. Within each cohort and distance group, we resampled enhancer–gene pairs with replacement 10,000 times (seed 42). Each draw retained the observed scores, labels and weights and used the same sampled pairs for every predictor. We calculated each AUPRC difference as the predictor AUPRC minus the comparator AUPRC within the same draw. We report pointwise 95% percentile confidence intervals and obtained two-sided P values by inverting the percentile intervals for the paired differences. The resampling unit was the tested link, including when several links shared a target gene. Benjamini-Hochberg adjustment was applied separately to the eight comparisons in Fig. 1b, the eight distal K562 comparisons in the Fig. 1c source data, and the eight held-out comparisons in Fig. 1d. Adjusted P values derived from raw values below bootstrap resolution are reported as upper bounds. Tables S4 and S5 give the AUPRC differences, pointwise confidence intervals, raw and adjusted P values, and comparison family.

### M5. Prediction of expression changes from prime editing

Predictions from AlphaGenome, Cerberus, Borzoi, and Enformer were compared with measured changes in *PPIF* expression following sequence edits to candidate regulatory elements via Variant-EFFECTS^35^ and Swap-seq^37^ in THP-1 cells (Fig. 1e–i). The Variant-EFFECTS comparison contained 222 distinct edits: 83 promoter substitutions, 41 promoter insertions, and 98 enhancer substitutions. Experimental effects were taken from the source study’s Table S3^35^ for 219 edits and from IGVF for three additional promoter substitutions (IGVFDS3423PSID). These three substitutions had one, two, and four qualifying FlowFISH measurements, below the source study’s stated minimum of six. Two insertion alleles measured in both promoter screens contributed once, using the insertion-screen estimates included in the source study’s Table S3. Nonsignificant effects were retained.

The Swap-seq comparison used the full-precision experimental edit effect table for 109 edits at the *PPIF* locus. Alternate sequences were reconstructed by replacing the interval between the actual cut sites with the corresponding 71 bp mapping cassette. Cut coordinates were converted to GRCh38, with guide orientation and sequence identity checked at both junctions. The 109 edits comprised 464 designed cassette constructs, of which 453 were experimentally observed. Only observed constructs contributed to the primary edit-level predictions.

Reference and alternate sequences were evaluated in GRCh38 using the pretrained model checkpoints below. Variant-EFFECTS promoter inputs were centered on the original editing site; candidate enhancer and Swap-seq inputs were centered on the *PPIF* TSS. For length-changing edits, the left input boundary was held fixed and native sequence at the right boundary was extended or trimmed to preserve input length. Each checkpoint was evaluated in the forward and reverse-complement orientations at zero shift. Reverse-complement predictions were restored to reference orientation, including exchange of paired strand tracks.

| **Model** | **Effective input context (bp)** | **Checkpoints** | **Output bin (bp)** | **THP-1 CAGE tracks** | **CD14 RNA-seq track** |
|---|---|---|---|---|---|
| AlphaGenome | 1,048,576 | 1 all-folds | 1 | 148, 421 | 41 |
| Cerberus | 786,432 | 8 | 32 | 1222, 1223 | 3319 |
| Borzoi | 524,288 | 4 | 32 | 86, 87 | 6292 |
| Enformer | 196,608 | 1 | 128 | 4718 | N/A |

Track indices are zero-based within the indicated model output head. Enformer received a 393,216 bp input, of which the central 196,608 bp contributed to its effective context; its predictions covered the central 114,688 bp. Borzoi outputs excluded 512 bp at each input boundary. AlphaGenome and Cerberus outputs covered their complete inputs.

CAGE was summed over the same 768 bp reference interval centered on the *PPIF* TSS, chr10:79347084-79347852, for both studies and all models. Plus- and minus-strand tracks were summed where available; Enformer used its unstranded track. RNA-seq was summed over the 2,671 bp GENCODE v46 *PPIF* exon union using plus-strand CD14 monocyte tracks as a proxy for THP-1. Alternate predictions were aligned to reference coordinates before applying either mask. The shared-length portion of a replacement remained left-aligned, excess deleted reference positions contributed zero, and excess inserted sequence was max-pooled at the insertion anchor. Native output bins contributed in proportion to their overlap with the reference mask, assuming constant signal density within each bin.

Model-specific output transformations were reversed before signal aggregation. For Borzoi, predictions were divided by the track scale, values above 384 were transformed as (*z* − 384)^2^ + 384, and RNA values were then raised to the power 4/3. CAGE and RNA scales were 1 and 0.3, respectively. Cerberus predictions were transformed as ((*z* + 1)^2^ − 1)/*s*, with scale *s* = 1 for CAGE and *s* = 0. 3 for RNA. AlphaGenome and Enformer outputs required no additional inverse transformation. Subsequent pseudocounts of 0.001 per reference exon base were added to each *PPIF* exon sum.

Reference and alternate signals were averaged separately across checkpoints and orientations before calculating effects. We calculated percent changes for each construct, then averaged barcode effects within design groups, design groups within retained FlowFISH replicates, and replicate means within each edit. As in the experimental analysis, we excluded FlowFISH replicates 4 and 5 of biological replicate 1.

Variant-EFFECTS edits each contributed one alternate sequence. An alternate sequence CAGE signal of 0 corresponded to a predicted change of -100%. Predictions were compared with measured percent changes without calibration.

We defined the shared edit cohort by requiring complete effective input context and finite predictions for the seven original model-readout combinations. We evaluated both AlphaGenome 2 readouts on these same edits (M11a). This retained all 222 Variant-EFFECTS edits and 102 Swap-seq edits. The *ZCCHC24* promoter edit was explicitly excluded because its measured effect could reflect a *trans* effect; it also lay outside the shared model context. Proximal edits were defined as those within 10 kb of the *PPIF* TSS, including the boundary, and distal edits as those beyond 10 kb. Variant-EFFECTS distances used the reference-allele midpoint; Swap-seq distances used the supplied source annotations. In total, the edits evaluated from each study comprised 124 proximal and 98 distal Variant-EFFECTS edits, and 33 proximal and 69 distal Swap-seq edits.

AlphaGenome, AlphaGenome 2, and Cerberus CAGE scatterplots pooled the studies, giving 324 edits with 157 proximal and 167 distal observations (Fig. 1e-g). Pearson correlation and Lin’s concordance correlation coefficient (CCC)^46^ were calculated separately within each distance group. Model-readout summaries used CCC separately for each study and distance group (Fig. 1h, i). We compared proximal and distal Pearson r and CCC using 10,000 bootstrap samples of edits stratified by distance group and report two-sided adjusted P values.

### M6. Model agreement and feature-distribution comparisons

The first comparison assessed whether predictors ranked the same enhancer-gene pairs similarly (Fig. 2b). All 10 Spearman correlations used the same 9,053 K562 pairs passing the same seven-predictor eligibility filter (n = 433 positives).

To examine the regulatory features associated with AlphaGenome and the ENCODE-rE2G predictions, their positive and negative calls were compared at similar recall. Fig. 2c compared AlphaGenome permutation with the DNase-only ENCODE-rE2G on 9,053 pairs (434 positives, 304 recovered per model). Fig. S2a compared AlphaGenome permutations with the full-feature ENCODE-rE2G on 9,090 pairs (439 positives, 308 recovered per model). Thresholds were set separately on each comparison cohort to recover at least 70% of positives and held fixed during resampling.

For a given feature, let *X*^+^ and *X*^−^ denote measurements from randomly selected model-positive and model-negative pairs. Separation was quantified using Cliff’s delta, with ties contributing zero:

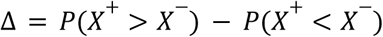

The difference Δ*_Alp_*_ℎ*aGenome*_ − Δ*_rE_*_2*G*_ was evaluated using 10,000 paired target gene bootstrap resamples, retaining all pairs belonging to each sampled gene and keeping model calls fixed. Intervals were pointwise 95% percentile intervals without correction for multiple comparisons. These comparisons describe associations between regulatory features and model calls; they do not directly measure either model’s dependence on a feature.

### M7. Sequence ablations

Regional ablations targeted five disjoint reference masks for each candidate element–gene pair: the exact candidate enhancer interval; the 2 kb immediately outside each candidate enhancer boundary; a promoter interval extending 500 bp on either side of the target gene TSS; the 2 kb immediately outside each promoter boundary; and the intervening sequence remaining between the inward-facing candidate enhancer and promoter flanks (Fig. 2d). Pairs were retained only when the candidate enhancer and promoter intervals were separated by more than 4 kb and all masks fitted within the model input. Each region received three independently seeded reference shuffles, with each contiguous interval dinucleotide-shuffled separately. Each reference background was scored using the permutation method. Pair-specific focal-perturbation seeds were shared across conditions, including the native control.

Regional ablations were conducted after removing the target gene’s annotated exons from all five reference masks. Exons were unioned across transcripts using GENCODE v46, and each remaining contiguous interval was shuffled separately. Exons belonging exclusively to other genes remained eligible for editing. Exon protection applied only to reference edits: the subsequent 2 kb focal-candidate enhancer perturbation shuffled all sequences within its window, including any exonic sequence or enhancer-flank sequence. Empty reference masks were retained as unchanged backgrounds and received the same focal-enhancer scoring procedure. The exon-protected experiment reused the native control from the original regional experiment.

Feature-specific ablations targeted non-promoter enhancer candidates, annotated promoters, gene exons, and FiNeMo-selected CTCF motif cores (Table S2; Fig. S2d,e). Promoters were defined by 1 kb TSS-centered intervals; exons were unioned across transcripts with promoter bases removed; and CTCF annotations comprised 15 bp motif cores. Overlapping intervals were merged within each feature class. The focal candidate enhancer and complete target gene interval were protected with 1 kb flanks. Each class was targeted across the full unprotected internal span and in candidate enhancer-proximal or gene-proximal regions extending inward and outward to 20 kb from the original candidate enhancer or gene boundaries. Protection therefore left at most 19 kb editable on each side. Where inward regions overlapped, they were divided at the midpoint of the unprotected gap.

Each contiguous interval within an actual feature mask was dinucleotide-shuffled and compared with four independently seeded translations of that mask within the same region. Translations used nonzero circular shifts over the concatenated eligible sequence, preserving the number of masked bases and their circular spacing in those coordinates. Intervals were split where necessary at genomic gaps or circular boundaries; overlap with the original mask was allowed. Each translated control received an independent background shuffle. Actual and translated backgrounds were scored using three focal-candidate enhancer perturbations, with pair-specific focal-perturbation seeds shared across conditions. Fig. S2d shows actual-mask AUPRC minus translated-control AUPRC for each control, with a black line indicating their mean. All four contrasts used the same shuffled actual background.

Composition controls shuffled 25%, 50%, 75%, or 100% of eligible internal sequence after protecting the focal candidate enhancer and complete target-gene interval with 2 kb flanks (Fig. S2f). Selected sequences formed a centered block, evenly distributed 100 bp blocks, or randomly selected individual bases. Centered and distributed blocks were edited using dinucleotide shuffling, random permutation of their existing nucleotides, or independent replacement with uniformly sampled A, C, G, or T. Each block was edited separately. For the sparse single-base layout, existing nucleotides were permuted collectively among selected positions or replaced by uniformly sampled nucleotides. The number of selected bases was matched across layouts and methods for each pair and fraction. Each background was scored using ten focal-candidate enhancer perturbations. Fig. S2g shows score and RNA agreement for the distributed 100 bp layout.

Regional ablations used a fixed cohort of 9,512 K562 pairs, including 387 positives. Feature-specific comparisons retained only pairs with at least one base in the actual feature mask and used identical pairs for the native background, actual ablation, and all translated controls. These cohorts contained 5,447 to 9,321 pairs and 112 to 398 positives. Nonempty masks that left the sequence unchanged were retained. Composition comparisons used a common cohort of 9,514 successfully scored pairs, including 351 positives.

AUPRC used the main benchmarking estimator. For composition controls, performance was expressed as edited-background AUPRC minus native AUPRC on the same pairs. Changes in predicted RNA were measured before focal-candidate enhancer shuffling. For pair *i*, let 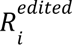 and 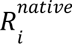 be the corresponding exon sums. Fig. 2d and Fig. S2b report mean pairwise percent decreases in RNA on the linear scale. For Fig. S2f, the expression readout was

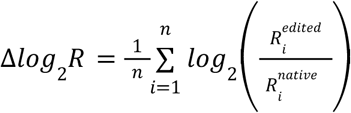

Agreement between native and edited backgrounds was measured separately for enhancer–gene linking scores and predicted RNA using Spearman correlation. Correlations in Fig. S2c,e,g used all eligible pairs, whereas scatterplots displayed benchmark-positive pairs.

Composition-control intervals used 1,000 paired target gene bootstrap draws with seed 42. Each draw included all pairs belonging to each sampled gene, including repeated draws of the same gene. Differences were calculated within draws before taking the 2.5th and 97.5th percentiles. Scores and shuffle realizations were held fixed. Diagnostic bootstrap intervals for feature-specific actual-versus-translated differences used the same procedure within each condition-specific cohort, without multiplicity adjustment. The four control contrasts plotted in Fig. S2d are not confidence intervals.

### M8. Promoter responsiveness in MPRA constructs

AlphaGenome predictions were compared with an upstream, AAVS1-integrated enhancer-promoter MPRA to examine whether the model reproduced enhancer activity, basal promoter strength, and promoter responsiveness^15^ (Fig. 2e–i). Sequences were reconstructed from the annotated template and supplied insert sequences for the 203-enhancer by 78-promoter and 30-enhancer by 500-promoter libraries (GSE334082; Table S2). Parameters were estimated separately within each library.

Constructs were placed in the forward orientation at offset 6,212 bp in a 16,384 bp input. All used barcode GTGCTCCCTCGATAAC and shared flanking sequence drawn from an hg38 chromosome 1 gene-desert interval, dinucleotide-shuffled with seed 20260526. Holding the barcode, placement, and flanks fixed confined sequence differences to the assayed inserts. RNA was summed over the reporter exon union, including the barcode, using unstranded K562 polyA+ RNA-seq track 571.

Pairs required available source estimates of promoter responsiveness and basal strength and at least ten experimental barcodes. Following the source analysis, enhancer IDs containing “seq14780” or “gabpa” were excluded. This retained 10,405 enhancer–promoter pairs. Barcode counts determined eligibility but did not weight parameter estimates.

Predicted RNA and measured reporter expression were aligned before estimating the regulatory parameters. For enhancer *e* and promoter *p*, let *R_ep_* be the predicted reporter exon sum, and *y_ep_* the supplied experimental *log*_2_ expression. Predicted sums were transformed as *z_ep_* = *log*_2_ (*R_ep_* + 10^−6^). Means µ and sample standard deviations σ were calculated across the 10,405 pairs pooled across libraries. Aligned *log*_2_ predictions were

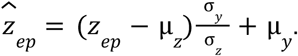

Parameter estimation used these aligned log-expression values. Basal strength was estimated using the source negative-control enhancers, identified by “seq5999”, “noTFBS”, or “CTCF”. Let *C_p_* be the surviving enhancer controls for promoter *p*. Predicted and experimental basal strengths were calculated as mean *log*_2_ expression across these controls:

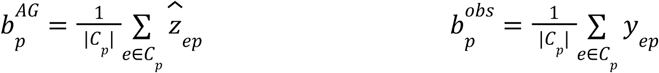

Promoters without a surviving control lacked a basal estimate. Enhancer activity was then measured as the mean difference between log-expression and promoter log-basal strength. For eligible promoter set *P_e_*, with at least 15 promoters per enhancer, predicted activity *a_e_* and observed activity 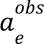 were:

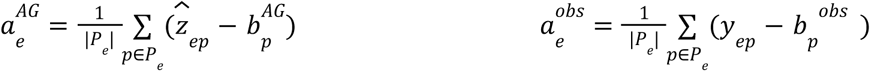

Both activities were expressed as *log*_2_ fold changes relative to basal expression.

Promoter responsiveness describes how strongly expression changes as enhancer activity increases, given the promoter’s basal strength. In the source model, expression *E_ep_* depends on basal strength *P_basal_*_,*p*_, enhancer activity *E_activity_*_,*e*_, and responsiveness *P_resp_*_,*p*_ through

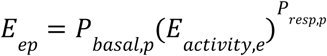

For AlphaGenome, the estimated log-basal strength was held fixed and the responsiveness slope fitted without an additional intercept. Using enhancer activity *a_e_* defined above, let 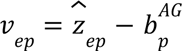. For each promoter’s eligible enhancer set *H_p_*, the fitted slope was:

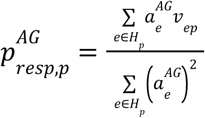

Fits required at least four eligible enhancers with varying activity. Observed responsiveness was taken from the supplied experimental fit. The comparisons contained 186 enhancer activity estimates and 325 promoter estimates for basal strength and responsiveness (Fig. 2f–i). A sequence present in both libraries retained a separate estimate in each. Pearson and Spearman correlations described agreement and the relationship between basal strength and responsiveness (Fig. S3c). Pooled significance tests were omitted because sequences could contribute repeated estimates.

### M9. Promoter motif annotations and in-genome promoter swaps

Promoter motif annotations were taken from K562 ProCapNet motif instances, accession ENCFF070AVM^52^ (Table S2). Calls were transferred only when the full motif interval mapped to identical, contiguous sequence in an assayed promoter insert. Coordinate-based inserts were checked against hg38 and after hg19-to-hg38 conversion. Other inserts were aligned within the source gene’s TSS neighborhood, retaining exact-match segments. TATA and TATATA calls were combined; ETS and YY1 remained separate families.

Motif comparisons excluded mixed-family and unannotated estimates (Fig. S3q). Boxes show the median and interquartile range, with whiskers extending to the most extreme observations within 1.5 times the interquartile range of the box boundaries. Comparisons were descriptive, without significance tests.

Housekeeping status was assigned using the ENCODE-rE2G ubiquitous-expression annotation for each promoter’s source gene (Table S2). All donor promoters used the same host for a given enhancer interval, including when multiple genes were CRISPRi targets or the assigned enhancer–gene pair lacked a CRISPRi measurement. Gene symbols were matched exactly to the K562 feature table, with annotation values of 1 and 0 defining housekeeping and non-housekeeping classes, respectively. Promoters lacking a matched annotation were excluded. Comparisons retained 165 promoter/library estimates shared across MPRA, AlphaGenome reporter, and in-genome predictions: 77 housekeeping and 88 non-housekeeping estimates (Fig. S3p).

To examine genomic context, assayed promoters were placed into in-genome enhancer–gene configurations (Fig. S3a). Each enhancer was assigned a host gene using its source annotation and K562 CRISPRi evidence, with ABC or proximity to an expressed gene used when stronger evidence was unavailable (Table S2). Host selection did not use AlphaGenome predictions.

The exact assay promoter fragment replaced an equal-length footprint at the host TSS, preserving its transcription-oriented TSS offset. Minus-strand hosts received the reverse-complemented insert. Sequences were scored in 1,048,576 bp windows centered on the host TSS, using track 571 and the selected host transcript’s exon union. Promoter replacement altered the GT dinucleotide at an annotated host splice donor in 856 of 12,122 scored pairs. Pairs were excluded if the enhancer or complete exon union fell outside the window, or the focal enhancer overlapped the inserted promoter. Focal enhancers overlapping the exon union were additionally excluded from calibration and parameter estimation.

Three shuffled backgrounds were generated per promoter–host combination, targeting all mapped, screened enhancer intervals from both libraries fully contained within the host window. Their union was partitioned at enhancer, exon, and promoter-footprint boundaries. Screened enhancer blocks outside the inserted promoter and exon union were dinucleotide-shuffled, preserving endpoints and N positions. Seeds depended on host, block coordinates, and replicate (base seed 20261013), giving shared blocks identical shuffles across promoters. Each enhancer-present sequence restored the native focal interval in its matched background, including overlaps with other screened intervals. All other sequence remained identical between conditions. Enhancers sharing a promoter–host combination shared backgrounds.

Predicted RNA was summed across the host transcript’s exon union, transformed as *Log*_2_ (*RNA* + 10^−6^), and averaged across three shuffles separately for enhancer-present and background sequences. Enhancer-present means were aligned to experimental expression using the pooled mean and sample-standard-deviation transformation described above. Calibration followed reporter eligibility criteria and the in-genome exclusions, requiring finite, nonnegative predictions for both conditions. This retained 7,151 of the 10,405 reporter-analysis pairs: 4,663 from the 203-enhancer by 78-promoter library and 2,488 from the 30-enhancer by 500-promoter library. The same fitted transformation was applied to background means.

Basal strength was defined separately for promoter *p* at host locus *l*. Let 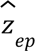 be the aligned mean log-expression of the three enhancer-present sequences, and *l*(*e*) the host locus assigned to enhancer *e*. Within each library, enhancer activity was the mean difference from matched log-basal strength across eligible promoters *P_e_*, requiring at least 15 promoters:

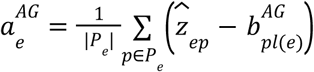

Promoter responsiveness was fitted without an additional intercept, holding the locus-specific basal strengths fixed. For 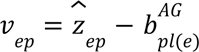 and eligible enhancer set *H_p_*, the fitted slope was

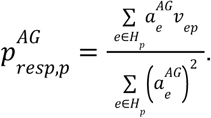

Fits required at least four eligible enhancers with varying activity. In-genome basal strengths retained effects of unscreened regulatory sequence and host context, and alignment did not adjust for transcript length.

Expression comparisons included all pairs with finite measured expression and finite, nonnegative predictions in the respective context: 17,067 reporter and 12,122 in-genome records (Fig. S3b). In-genome values were aligned mean log-expression across three enhancer-present sequences. Display inclusion did not require barcode thresholds, enhancer-ID filters, source parameter availability, reporter basal support, or predictions in both contexts. Calibrations fitted on 10,405 reporter and 7,151 in-genome pairs were applied without refitting.

Experimental parameter estimates were those shown in Fig. 2f-h (MB). Comparisons contained 145 in-genome enhancer activity estimates and 321 basal-residualized responsiveness estimates (Fig. S3j,l). The basal comparison contained 3,419 promoter–host/library observations spanning 325 promoter/library estimates and 42 hosts, retaining all scored hosts with an experimental basal estimate regardless of parameter-fit eligibility (Fig. S3k,o). Each point used the aligned background log-expression averaged across three shuffles at one host, with experimental basal strength fixed across hosts for each donor promoter/library. For Fig. S3n, predicted basal strength was averaged equally across scored hosts for each donor promoter per library. The basal-versus-responsiveness comparison contained 325 MPRA and 321 in-genome estimates (Fig. S3m). For this display only, in-genome basal strengths were averaged equally across distinct hosts within each promoter/library’s parameter-estimation cohort. Motif comparisons contained 178 MPRA, 178 reporter AlphaGenome, and 175 in-genome AlphaGenome estimates (Fig. S3q). Pearson and Spearman correlations were descriptive. Pooled significance tests were omitted because sequences and host contexts could contribute repeated estimates.

### M10. CTCF architecture experiments

The *Car2* architectures studied by Földes and colleagues were reconstructed to test whether AlphaGenome reproduced expression changes associated with CTCF placement^11^ (Fig. 2j). Coordinates were recovered from the mm10 reference and the donor maps accompanying the original *Car2* experiments^53^ (Table S2). The baseline was the CE1-deleted allele without an ectopic cassette. Reporter tags were omitted, so the model readout was native *Car2* RNA.

The intervening cassette was reconstructed from donor pKH072, containing opposing CTCF blocks separated by a human spacer. Promoter-side and enhancer-side cassettes were approximated from this donor because their exact experimental sequences were unavailable. Edited sequences were placed in 1,048,576 bp windows, with exon coordinates adjusted for insertions and deletions. RNA was summed over the *Car2* exon union using mouse ES-Bruce4 polyA+ plus-strand RNA-seq track 26.

Experimental values were digitized from the eight untreated conditions in the source study’s Fig. 5B. Each measurement or prediction was divided by its own no-insertion baseline, retaining separate normalization for reporter fluorescence and predicted RNA. Digitized measurements and AlphaGenome predictions were displayed as single values.

The cassette-placement experiment was extended to ten K562 loci with distal CRISPR-validated enhancers (Fig. 2m,n; Fig. S4). Each gene was represented by one unique selected CRISPR-validated enhancer. Selection prioritized enhancer-to-TSS edge gaps of 100–170 kb; pairs with *ST3GAL5* (88.6 kb) and *TPD52L1* (187.9 kb) were included to obtain ten loci. The range was chosen to be similar to the *Car2* locus used in *Földes et al.*^11^ to demonstrate the impact of cohesin loop extrusion on distal enhancer–gene regulation. CRISPRi effect size and H3K27ac signal at the enhancer were prioritized in selection. Each locus was evaluated in its native background and after shuffling eligible competing enhancer intervals and endogenous CTCF motif cores (“scrubbed”). The focal enhancer, target promoter, and target exons were protected. The promoter-side cassette was placed 1.5 kb from the TSS on the side away from the enhancer; the enhancer-side cassette was placed 500 bp beyond the enhancer, away from the promoter. An intervening cassette was inserted between them. In both *Car2* and human constructs, the flanking promoter or enhancer cassettes faced inward toward the enhancer–promoter interval, while the intervening cassette was divergent. Orientations were verified directly from the reconstructed sequences. Cassette combinations were compared with the matched no-insertion sequence within each background.

Predictions used 1,048,576 bp inputs. We summed strand-matched K562 PolyA+ RNA-seq predictions over the target exon union, defined as the union of exons from GENCODE v46 target gene transcripts starting within 500 bp of the nominated TSS (plus strand, track 119; minus strand, track 390). Condition-to-baseline ratios were calculated within each locus and background before averaging across the ten loci. Figure 2m shows the mean and standard error across ten loci. Figure S4c shows per-locus AlphaGenome predictions.

Contact predictions used HCT116 *in situ* Hi-C track 2 as a proxy because a K562 contact track was unavailable. Track indices are zero-based within the corresponding PyTorch port output head. Predictions had 2,048 bp resolution. We used all enhancer-by-promoter pixels from bins overlapping the selected intervals. At *Car2* (mouse embryonic stem-cell Hi-C track 3), we exponentiated the condition-minus-control difference in mean log enrichment. At the human loci, we exponentiated each pixel before averaging and divided the condition mean by its matched no-cassette mean. Figure 2n shows the mean and SEM across the ten native loci. Figure S4b shows both backgrounds by locus. Cassette insertions can alter enhancer-promoter separation and hence the distance expectation underlying that enrichment.

One-dimensional cohesin-bridging simulations were implemented based on *Földes et al.*^11^ Edited-construct coordinates were represented in a 2 Mb domain with 500 bp lattice spacing and 13 cohesins. Cohesins loaded uniformly at permitted sites, extruded with one active leg, switched active legs after a mean attempted extrusion distance of 10 kb, and dissociated with a mean unobstructed processivity of 110 kb. Cohesins could not bypass one another. Each inserted three-motif CTCF block was represented by one directional barrier with capture probability 0.90 per encounter; capture persisted until cohesin dissociation. Of the capture probabilities tested (0.90, 0.95, 1.00), 0.90 minimized error against the seven nonbaseline *Car2* reporter measurements on the linear fold-change scale and was used at all loci. *Földes et al.* inferred a capture probability above 0.95 for I58 insulation using log-scale fits. The *Car2* locus additionally included a weak barrier 1 kb upstream of the TSS with capture probability 0.20 (as in Földes *et al.*), and CE2 was represented by a 3 kb interval. Human endogenous CTCF sites and competing enhancers were omitted, so native and scrambled backgrounds shared simulation geometries. Bridging occurred when the shortest enhancer–promoter path, allowing up to four cohesin-loop shortcuts, was at most 10 kb. Five independent trajectories per configuration each comprised 2,000 burn-in updates followed by 12 million measurement updates. Counts were pooled across trajectories before normalization to match no-cassette controls. The contact proxy counted all bridged steps equally. The expression proxy weighted rosette-bridged steps by 0.20 relative to ordinary bridged steps. Both were normalized to a no-cassette baseline of 1. Approximate 95% percentile bootstrap intervals used 5,000 resamples of the five trajectories, independently resampling each condition and its baseline and reusing the baseline resample across comparisons. For display, the Figure 2k,l axes were compressed sixfold above 1. Figure S4 expression and simulation-contact axes were linear through 2, compressed eightfold between 2 and 10, and fortyfold above 10. Tick labels retained untransformed values.

### M11a. AlphaGenome 2 inference and enhancer–gene scoring

AlphaGenome 2 predictions were obtained through the hosted API using the pretrained all-folds model (alphagenome v2.0.0). Each request specified one biosample. Human reference sequences and target exon unions were defined as in M1 (GRCh38, GENCODE v46).

Permutation scoring followed M2b. The smallest supported input (131,072, 524,288 or 1,048,576 bp) containing the enhancer midpoint and target exons with 5 kb margins was centered between the enhancer and gene-body midpoints. For each of ten dinucleotide shuffles of the 2 kb enhancer interval, the *log*_2_ ratio of reference to shuffled exon signal was calculated on the matched unstranded RNA-seq track. The mean across shuffles was the link score.

RNA-gradient scoring used a single 1,048,576 bp window centered on the target TSS. Observed unstranded RNA-seq tracks and tracks matching the gene strand were averaged before summing over exons. The gradient target was *ln*(*S* + 10^−6^), where *S* is this exon sum. Nucleotide gradients were mean-centered across channels and multiplied by the one-hot reference sequence. Absolute per-base contributions were scored using the Gaussian enhancer weights and whole-window normalization in M2c.

The CRISPRi comparisons included all 10,356 valid K562 pairs (471 positives) and 2,460 non-K562 pairs (72 positives). Each predictor received zero for its out-of-context or otherwise ineligible pairs. AUPRC was calculated overall and by absolute enhancer-to-TSS distance (<20 kb, 20 to <100 kb, and ≥100 kb), with uniform weights in K562 and published direct-effect weights in the non-K562 cells. Percentile intervals (95%) and two-sided Benjamini-Hochberg-adjusted P values used 10,000 paired link bootstraps (seed 42) as in M4 (Fig. 1b-d, Fig. S1c,d; AlphaGenome 1 comparison in S5a,b).

For *PPIF* edits, forward and reverse-complement predictions were averaged at zero shift. THP-1 CAGE was summed across both strands in the 768 bp TSS window, and plus-strand CD14 monocyte RNA-seq was summed over the 2,671 bp exon union (M5). Swap-seq construct effects were averaged in percent space within design groups, then across groups within each retained replicate and across replicates. Lin’s concordance correlation coefficient^46^ was calculated separately for proximal (≤10 kb) and distal (>10 kb) edits within each study (Fig. 1g-i; S5c,d).

### M11b. AlphaGenome 2 predictions of promoter responsiveness and CTCF cassette effects

The upstream MPRA constructs and pair filters were those described in M8. AlphaGenome 2 expression was calculated as *log*_2_ (*RNA* + 10^−6^), with unstranded K562 polyA+ paired-end RNA-seq signal summed over the reporter exon union, including the barcode. Predicted log_2_ expression was aligned to the mean and sample standard deviation of measured expression across 10,405 eligible pairs pooled across libraries. Enhancer activity and basal promoter strength were re-estimated within each library, and promoter responsiveness was fitted with basal strength held fixed (Fig. S5e-h). For Fig. S5g, responsiveness was regressed on log2 basal strength with an intercept separately within each assay and library. The residuals retained their original units.

The fitted reporter alignment was applied to all 17,067 constructs with measured MPRA expression and a valid AlphaGenome 2 prediction (Fig. S5i). Pearson and Spearman correlations used all pairs in each reconstruction.

The eight *Car2* alleles, digitized Földes reporter measurements and cohesin simulations were those described in M10. ES-Bruce4 plus-strand polyA+ RNA-seq predictions were summed over the *Car2* exon union (Fig. S5m). For contact, the imputed ES-E14 intact Hi-C map was used. The geometric mean of the 2,048 bp observed-over-expected pixels linking CE2 to the 1 kb *Car2* TSS interval was calculated for each allele (Fig. S5n). Each readout was divided by its own CE1-deleted, no-cassette baseline.

At the ten K562 loci, cassette effects were evaluated in native sequence. Strand-matched K562 polyA+ RNA-seq predictions were summed over the union of GENCODE v46 exons from transcripts starting within 500 bp of the nominated promoter (Fig. S5o). Contact enrichment was the arithmetic mean of the linear enhancer-by-promoter pixels in the HCT116 or K562 intact Hi-C map (Fig. S5p,q). Fold changes were calculated relative to the no-cassette control within each locus before taking the mean and SEM across loci.

## Data Availability

- CRISPR data in K562 and other cell types: https://github.com/EngreitzLab/CRISPR_comparison/tree/main/resources/crispr_data
- Sequence inputs and config files: https://zenodo.org/records/24738764

## Code Availability

- CRISPR benchmark: https://github.com/EngreitzLab/CRISPR_comparison
- AlphaGenome benchmark: https://github.com/EngreitzLab/sequence-model-benchmarking

## Acknowledgements

J.M.E. acknowledges support for this study from NIH-NHLBI (R01 HL171609; R01HL184893), the Applebaum Foundation, the Novo Nordisk Foundation Center for Genomic Mechanisms of Disease (Novo Nordisk Fonden NNF21SA0072102), Gordon and Betty Moore, and the BASE Research Initiative at Lucile Packard Children’s Hospital Stanford. Y.T. and M.U.S. acknowledge the support of the NSF Graduate Research Fellowship (DGE-1656518). M.U.S. is supported by a graduate fellowship award from Knight-Hennessy Scholars at Stanford University. A.R.G. acknowledges the support of R01HG011664 and the NHGRI Impact of Genomic Variation on Function Consortium (UM1HG011972). A.K. acknowledges support from the NHGRI Impact of Genomic Variation on Function Consortium (U01HG012069). We thank Stanford University and the Stanford Research Computing Center for providing computational resources and support as part of the Sherlock High-Performance Compute Cluster.

## Author Contributions

S.K.P. designed and performed all computational experiments, wrote the analysis code, and generated all results and figures. M.U.S. performed preliminary benchmarking of AlphaGenome against CRISPR perturbations. M.U.S. and A.R.G. contributed to enhancer–gene linking benchmarks and analyses of CTCF insertion and promoter responsiveness. M.U.S. contributed to analyses of sequence ablation and interpretability and figure development. Y.T. provided MPRA data and filtering criteria, and advised on the analysis of endogenous-context promoter responsiveness. A.K. advised on the preliminary AlphaGenome benchmarking analyses. S.K.P., M.U.S., and J.M.E. wrote the paper with input from all authors. J.M.E. provided overall supervision for the project.

## Conflict of Interest Statement

J.M.E. has received speaking honoraria from GSK plc and Roche Genentech. A.K. is on the scientific advisory board of Immunera, SerImmune, TensorBio, Cleria Health; is a consultant with Bristol Myers Squibb, Inari, was a consultant with Illumina and has a financial stake in Immunera, SerImmune, TensorBio, Cleria Health, DeepGenomics, Immunai and Freenome. The other authors declare no competing interests.

## Supplementary Figures

**Fig. S1.**
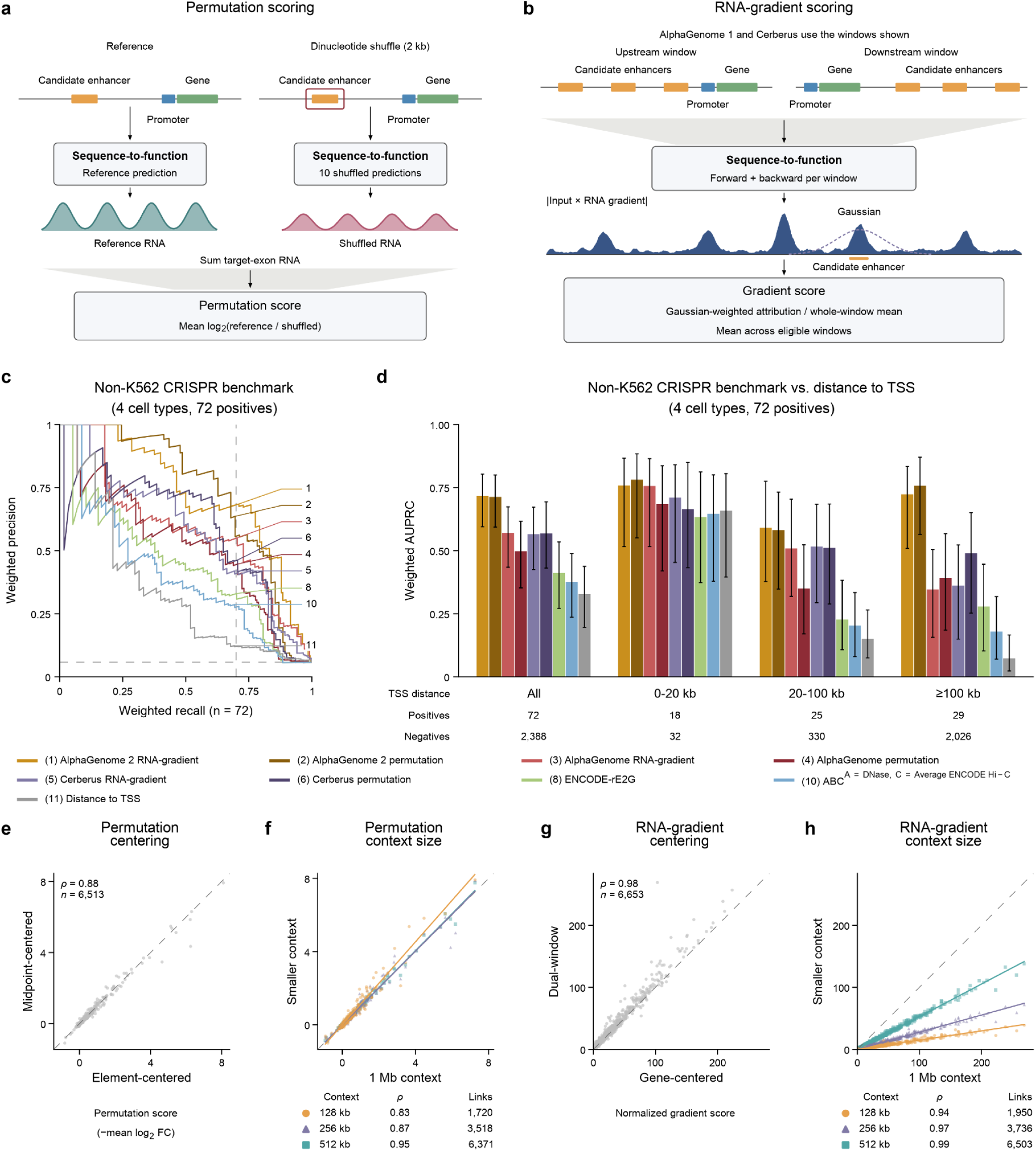
Scoring configurations and additional CRISPR benchmarks. **(a,b)** Schematics of midpoint-centered permutation scoring with ten 2 kb dinucleotide shuffles **(a)** and dual-window RNA-gradient scoring **(b)**. RNA-gradient scores are normalized within each window before averaging. Illustrative tracks are not to scale. **(c,d)** Precision-recall curves **(c)** and distance-stratified AUPRC **(d)**, with positives weighted by the probability that the pair represents a direct *cis* effect, for the 2,460 non-K562 pairs in Fig. 1d. Counts are shown beneath each group. Error bars show 95% intervals from 10,000 paired bootstrap resamples of enhancer–gene pairs. **(e)** Element-centered versus midpoint-centered permutation scores on 6,513 shared K562 pairs. **(f)** Permutation scores at fixed 128 kb, 256 kb, and 512 kb contexts compared to 1 Mb, using respective pairwise intersections of 1,720 pairs; 3,518 pairs; and 6,371 pairs. **(g)** Gene-centered versus dual-window RNA-gradient scores on 6,653 shared pairs. **(h)** Shorter dual-window scores versus 1 Mb, using 1,950, 3,736, and 6,503 shared pairs. Points in **e–h** are enhancer–gene pairs; dashed lines indicate equality and ρ denotes Spearman correlation. Colored lines in **(f)** and **(h)** are ordinary least-squares fits. Context lengths denote 131,072 bp; 262,144 bp; 524,288 bp; and 1,048,576 bp; each shorter-context comparison has its own scoreable cohort.

**Fig. S2.**
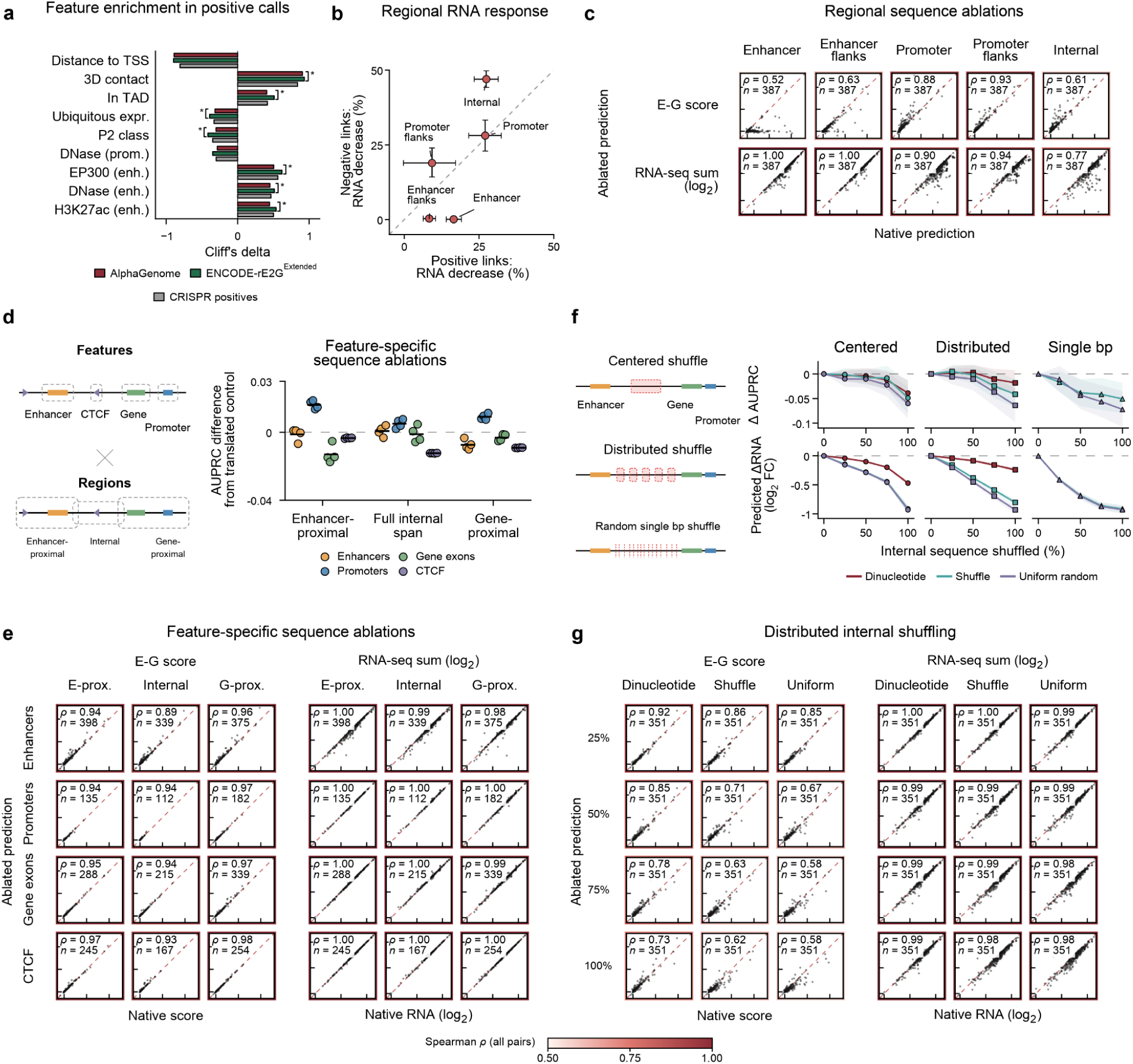
Sequence dependency of AlphaGenome. **(a)** Cliff’s delta between model-positive and model-negative calls for AlphaGenome and the full-feature ENCODE-rE2G at matched recall for nine features. Asterisks indicate between-model differences whose 95% gene-bootstrap intervals exclude zero, without multiplicity adjustment. **(b)** Mean percent changes in expression (RNA-seq) in CRISPR positives versus negatives upon differing regional ablations. Error bars show marginal 95% intervals from 10,000 target-gene bootstrap resamples. **(c)** Native versus regionally ablated enhancer–gene scores (top) and predicted RNA (bottom) for the 9,512 pairs in Fig. 2d. Each pair’s edited prediction averages three reference shuffles; RNA is log-transformed before averaging. Target-gene exons are protected from reference shuffling. **(d)** AUPRC differences after shuffling annotated features and rescoring the focal enhancer. Points show actual-mask minus translated-control AUPRC for four controls; black lines show means. The enhancer and full gene interval retain 1 kb flanks. Proximal regions extend inward and outward by up to 20 kb; short inward gaps are divided equally. **(e)** Native versus feature-ablated enhancer–gene scores (left) and RNA (right), using the condition-specific nonempty-mask cohorts in **(d)**: 5,447–9,321 pairs, including 112–398 positives. **(f)** Changes in AUPRC (top) and mean log2 RNA (bottom) after internal randomization, relative to native sequence, on 9,514 pairs. Centered blocks, distributed 100 bp blocks, and single-base layouts use the indicated randomization methods. Shading shows 95% intervals from 1,000 paired target-gene bootstrap resamples. **(g)** Native versus ablated enhancer-gene scores (left) and RNA (right) for the distributed-block conditions in **(f)**. Scatterplots in **c**, **e** and **g** show CRISPRi-positive links (387 in **c**, condition-specific counts in **e**, and 351 in **g**). Spearman ρ and red borders use all eligible pairs. Dashed red lines indicate equality. RNA is the log2-transformed target-gene exon sum before focal-enhancer shuffling.

**Fig. S3.**
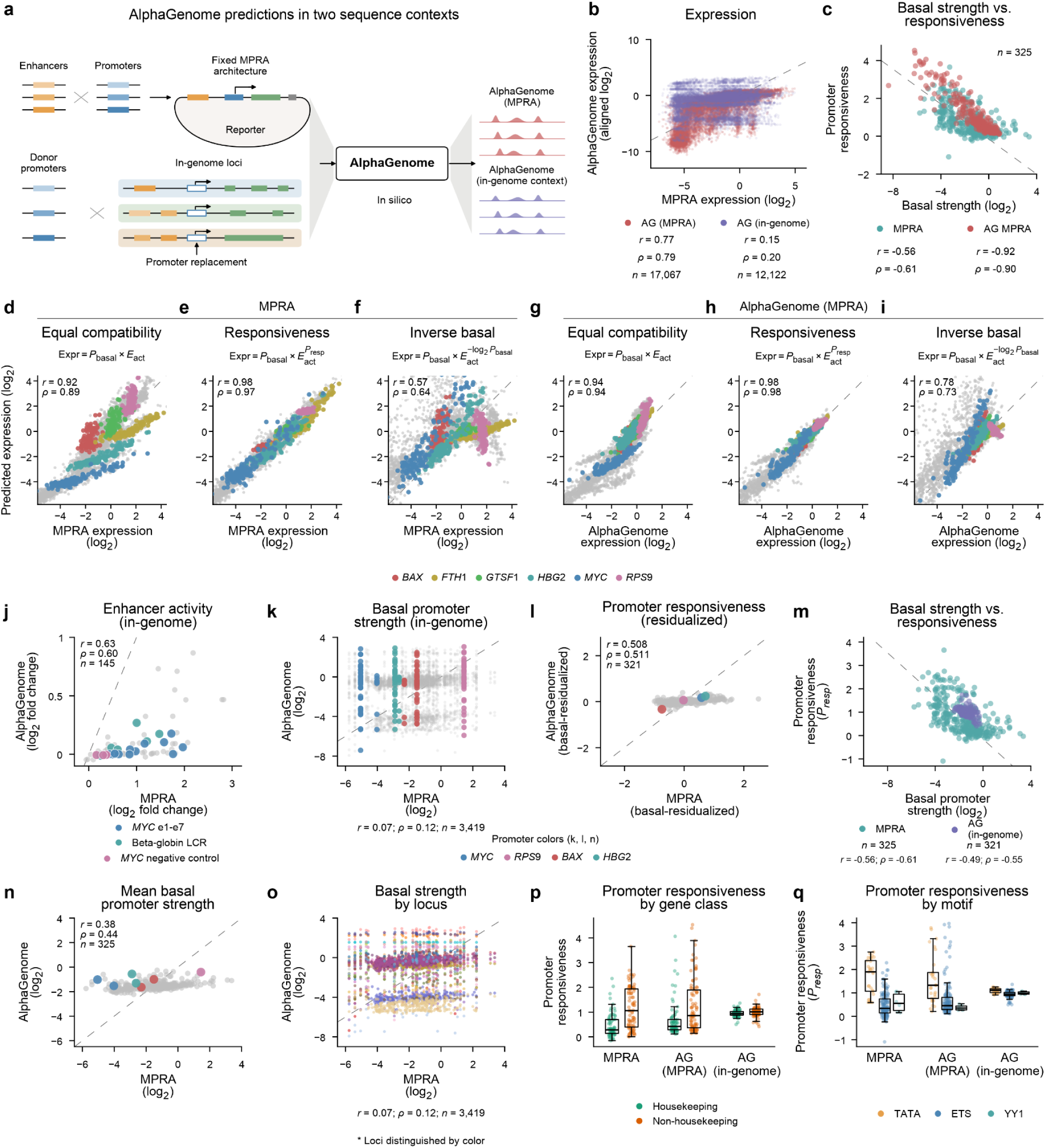
Predictions of promoter responsiveness in reporter and in-genome contexts. **(a)** Reporter constructs and endogenous promoter replacements with AlphaGenome RNA readouts. Profiles are illustrative. **(b)** Reporter and endogenous predictions versus measured MPRA expression for all records with finite measured expression and valid predictions: 17,067 reporter and 12,122 endogenous records. Endogenous values average log host-transcript exon sums across three shuffles. **(c)** Promoter responsiveness versus basal strength derived from AlphaGenome predictions of the MPRA constructs and observed experimental results (n = 325). **(d–i)** Three differing models and their alignment to observed and AlphaGenome predictions: **(d,g)** expression modeled with equal compatibility of promoters to enhancers; **(e,h)** expression modeled with an independent promoter responsiveness parameter *P_resp_* as an exponent on enhancer activity; and **(f,i)** expression modeled with promoter responsiveness computed as the inverse (negative log) of basal strength. All plots show model-predicted expression versus “ground truth” (**d-f** observed, **g-i** AlphaGenome; n = 5,592 enhancer–promoter pairs). **(j,l)** Endogenous enhancer activity (145 enhancer/library estimates) and basal strength-residualized responsiveness (321 promoter/library estimates) versus experimental estimates from Fig. 2. Endogenous effects subtract matched, locus-specific shuffled-background log-expression. **(k)** Locus-specific basal strength versus MPRA: 3,419 promoter-host/library values across 42 hosts. Points show aligned mean background log-expression across three shuffles; MPRA values remain fixed within each promoter/library. *MYC*, *RPS9*, *BAX*, and *HBG2* promoters are colored. **(m)** Promoter responsiveness versus basal promoter strength for both observed and AlphaGenome in-genome recapitulation. **(n, o)** Basal strength predictions by AlphaGenome (in-genome) versus observed, **(n)** averaged across loci (325 promoter/library estimates) or **(o)** colored by locus (3,419 promoter–host/library values). **(p)** Promoter responsiveness derived from experimental data or AlphaGenome predictions, stratified by whether the gene is ubiquitously and uniformly expressed across cell types (e.g., a housekeeping gene); “AG” indicates AlphaGenome. Mixed/unannotated classes and missing fits are excluded. Boxes show medians and quartiles; whiskers extend to observations within 1.5 interquartile ranges. **(q)** Promoter responsiveness derived from experimental data or AlphaGenome predictions, stratified by whether the promoter contains a TATA, ETS, or YY1 motif. Format as in **(p)**.

**Fig. S4.**
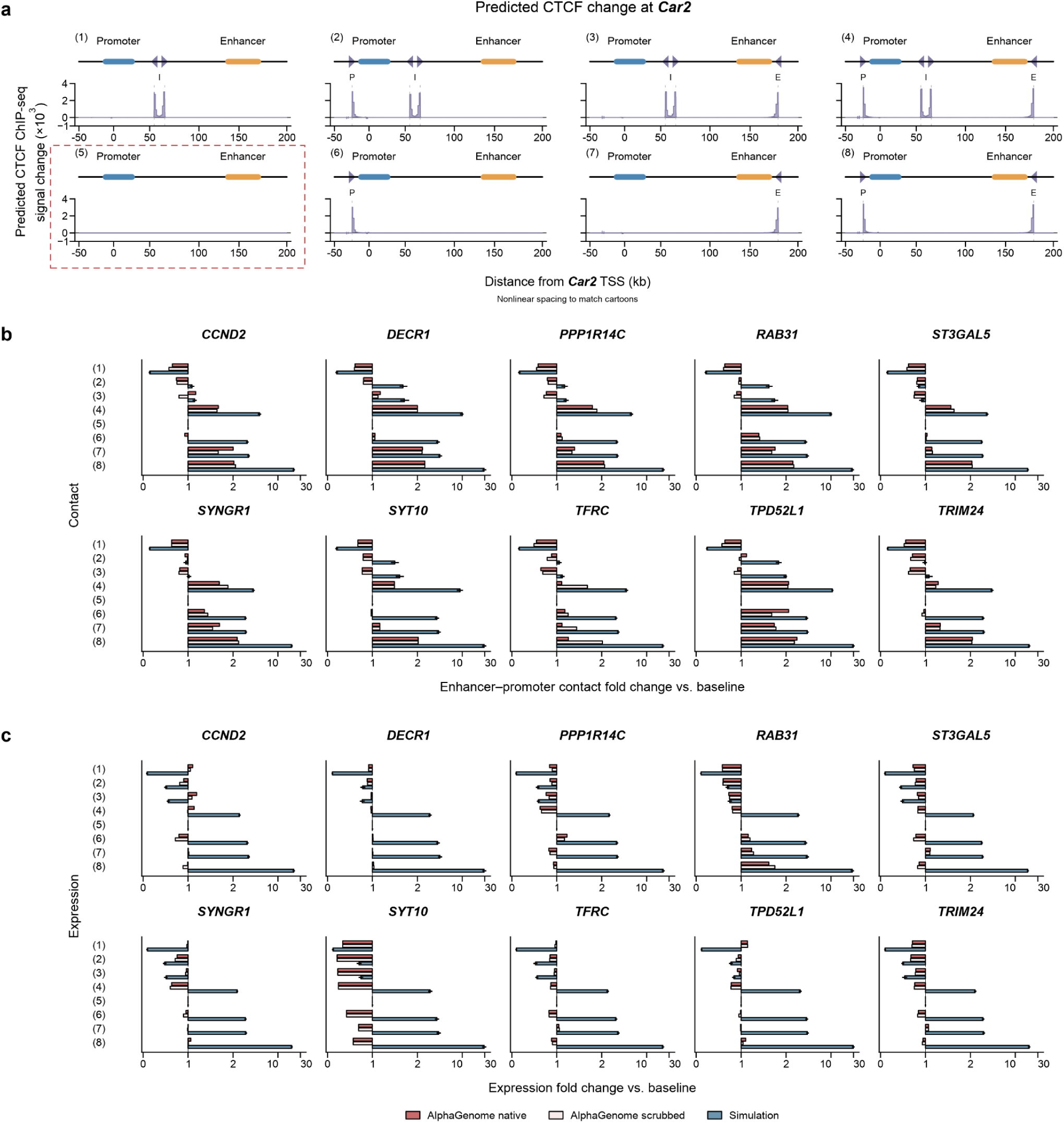
CTCF-placement predictions at additional K562 loci. **(a)** AlphaGenome CTCF ChIP-seq predictions showing predicted binding at inserted motifs at the *Car2* locus. **(b,c)** Simulated and predicted **(b)** contact enrichment changes and **(c)** expression fold changes across CTCF architectures at ten K562 loci. Dark and pale red denote native (intact existing candidate enhancers and CTCF motifs) and scrubbed (shuffled existing candidate enhancers and CTCF motifs, Methods) AlphaGenome predictions; blue denotes 1D simulation.

**Fig. S5.**
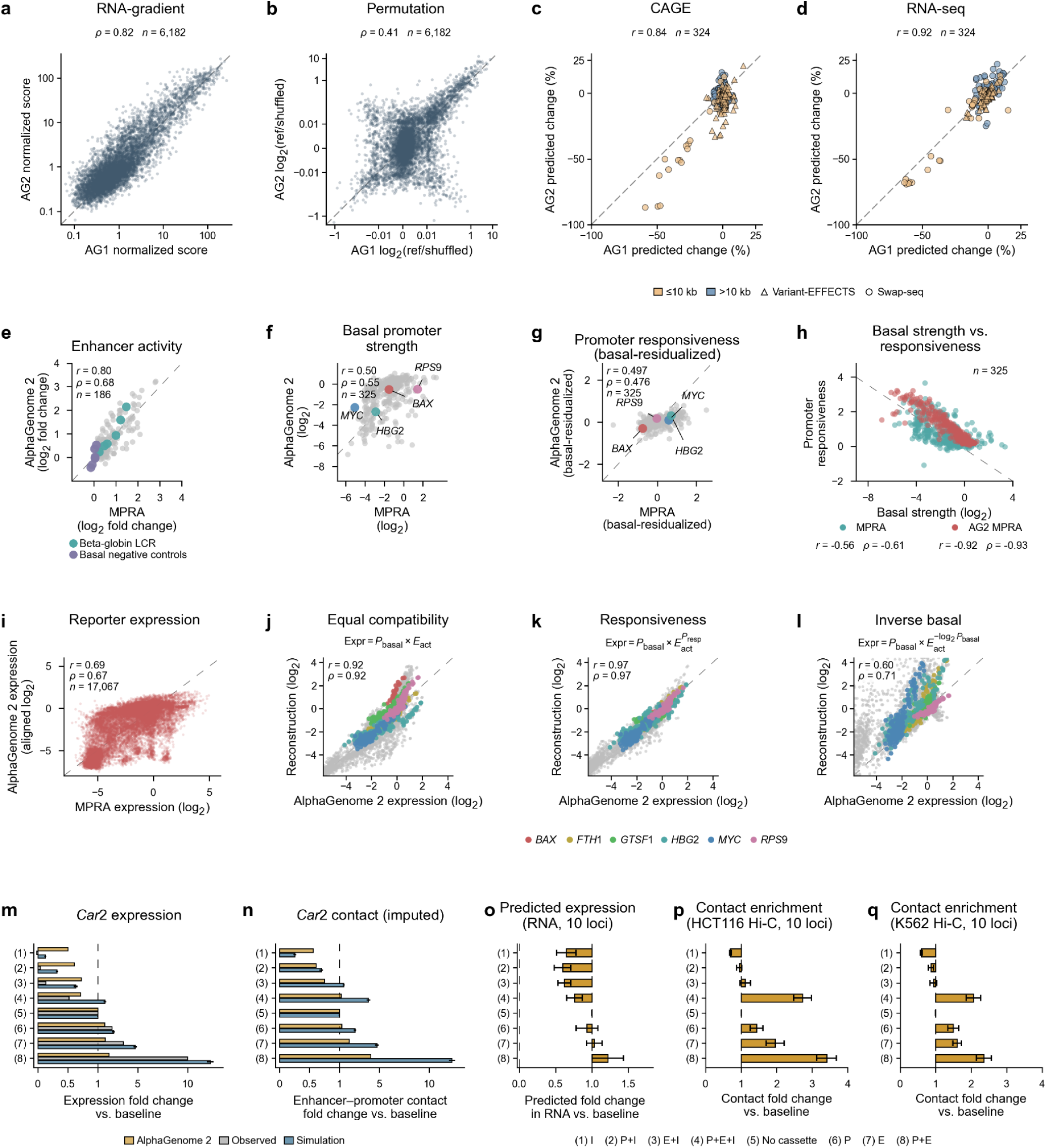
Benchmarking AlphaGenome 2 on enhancer–promoter MPRA and CTCF motif insertions. **(a,b)** AlphaGenome 1 vs. AlphaGenome 2 RNA-gradient **(a)** and permutation scores **(b)** for 6,182 K562 enhancer–gene links scored in context by all predictors scored in Fig. 1. Gradients use dual windows for AlphaGenome 1 and a TSS-centered window for AlphaGenome 2. **(c,d)** AlphaGenome 1 vs. AlphaGenome 2 predicted changes in *PPIF* expression for 324 Variant-EFFECTS and Swap-seq edits, using CAGE **(c)** or RNA-seq **(d)**. Colors and symbols are as in Fig. 1e,f. **(e–g)** Predicted versus measured MPRA enhancer activity (**e**, 186 enhancer/library estimates), basal promoter strength **(f)** and basal-residualized responsiveness (**g**; 325 promoter/library estimates in **f** and **g**). **(h)** Responsiveness versus basal strength in the MPRA and AlphaGenome 2 reporter predictions. **(i)** Predicted versus measured expression for 17,067 reporter constructs. **(j–l)** Reconstructions of AlphaGenome 2 reporter expression for 5,592 enhancer–promoter pairs using equal compatibility **(j)**, fitted promoter responsiveness **(k)**, or negative log_2_ basal strength as the responsiveness exponent **(l)**. **(m,n)** Measured, predicted, and simulated *Car2* expression **(m)** and predicted and simulated CE2–promoter contact enrichment **(n)**, relative to baseline. Contact predictions use imputed ES-E14 Hi-C. Simulation whiskers show 95% bootstrap intervals. **(o–q)** Predicted RNA fold change **(o)** and contact enrichment fold change using HCT116 **(p)** or K562 **(q)** Hi-C. Bars show mean and SEM across ten K562 loci, each normalized to baseline.

## Supplementary Tables

**Table S1: Software used for prediction and analysis**

The table lists the software used for model inference and benchmarking, with the version or source revision and analyses for which each tool was used.

**Table S2: Reference datasets and experimental sources**

The table identifies the source and application of each dataset, including accession numbers, genome assemblies, and source files, where available.

**Table S3: DNA sequence model inference tracks and output metadata**

For each model output track, the table gives the assay, biosample, and strand, and describes how predictions were aggregated for scoring.

**Table S4: Pairwise AUPRC comparisons and score correlations in K562**

The table reports pairwise AUPRC differences with bootstrap confidence intervals and Pearson and Spearman score correlations for 11 predictors evaluated on 10,356 K562 CRISPR-tested candidate element–gene pairs, overall, and stratified by distance from element to TSS.

**Table S5: Pairwise AUPRC comparisons and score correlations in non-K562 cell types**

The table reports pairwise differences in direct-effect-weighted AUPRC and unweighted Pearson and Spearman score correlations for nine predictors evaluated on 2,460 CRISPR-tested element–gene pairs pooled across GM12878, HCT116, Jurkat, and WTC11.

## Notes

https://github.com/EngreitzLab/sequence-model-benchmarking

https://github.com/EngreitzLab/CRISPR_comparison

https://zenodo.org/records/24738764

## References

1. Gschwind, A. R. et al. An encyclopedia of human enhancer-gene regulatory interactions. Nature 657, 179–190 (2026).

2. Nasser, J. et al. Genome-wide enhancer maps link risk variants to disease genes. Nature 593, 238–243 (2021).

3. Ulianov, S. V. & Razin, S. V. What is the role of cohesin in transcription regulation? Biochemistry (Mosc.) 91, 1550–1565 (2026).

4. Bergman, D. T. et al. Compatibility rules of human enhancer and promoter sequences. Nature 607, 176–184 (2022).

5. Dann, E. et al. Trait Causal Models: from GWAS, perturbations, and omics to predictive models of human biology. (2026) doi:10.5281/ZENODO.23426258.

6. Fulco, C. P. et al. Systematic mapping of functional enhancer-promoter connections with CRISPR interference. Science 354, 769–773 (2016).

7. Visel, A. et al. ChIP-seq accurately predicts tissue-specific activity of enhancers. Nature 457, 854–858 (2009).

8. Fulco, C. P. et al. Activity-by-contact model of enhancer-promoter regulation from thousands of CRISPR perturbations. Nat. Genet. 51, 1664–1669 (2019).

9. Rao, S. S. P. et al. A 3D map of the human genome at kilobase resolution reveals principles of chromatin looping. Cell 159, 1665–1680 (2014).

10. Zuin, J. et al. Nonlinear control of transcription through enhancer-promoter interactions. Nature 604, 571–577 (2022).

11. Földes, T., et al. Cohesin bridging as a physical principle of enhancer-promoter communication. bioRxiv (2026) doi:10.64898/2026.05.07.723561.

12. Guckelberger, P. et al. Cohesin-mediated 3D contacts tune enhancer-promoter regulation. bioRxiv 2024.07.12.603288 (2024) doi:10.1101/2024.07.12.603288.

13. Martinez-Ara, M., Comoglio, F., van Arensbergen, J. & van Steensel, B. Systematic analysis of intrinsic enhancer-promoter compatibility in the mouse genome. Mol. Cell 82, 2519–2531.e6 (2022).

14. Martinez-Ara, M., Comoglio, F. & van Steensel, B. Large-scale analysis of the integration of enhancer-enhancer signals by promoters. Elife 12, RP91994 (2024).

15. Tan, Y. et al. Intrinsic promoter responsiveness dictates sensitivity to transcriptional activation by enhancers. bioRxiv 2026.06.25.734173 (2026) doi:10.64898/2026.06.25.734173.

16. Delaneau, O. et al. Chromatin three-dimensional interactions mediate genetic effects on gene expression. Science 364, eaat8266 (2019).

17. Corradin, O. et al. Combinatorial effects of multiple enhancer variants in linkage disequilibrium dictate levels of gene expression to confer susceptibility to common traits. Genome Res. 24, 1–13 (2014).

18. Claussnitzer, M. et al. FTO obesity variant circuitry and adipocyte browning in humans. N. Engl. J. Med. 373, 895–907 (2015).

19. Ulirsch, J. C. et al. Systematic functional dissection of common genetic variation affecting red blood cell traits. Cell 165, 1530–1545 (2016).

20. Lupiáñez, D. G. et al. Disruptions of topological chromatin domains cause pathogenic rewiring of gene-enhancer interactions. Cell 161, 1012–1025 (2015).

21. Siraj, L. et al. Functional dissection of complex trait variants at single-nucleotide resolution. Nature 1–11 (2026).

22. Kathail, P., Bajwa, A. & Ioannidis, N. M. Leveraging genomic deep learning models for the prediction of noncoding variant effects. Nat. Genet. 58, 2757–2771 (2026).

23. Srivastava, D. et al. Borzoi-informed fine mapping improves causal variant prioritization in complex trait GWAS. bioRxiv 2025.07.09.663936 (2025) doi:10.1101/2025.07.09.663936.

24. Cheng, J. et al. AlphaGenome Atlas: In Silico Mutagenesis of the Entire Human Genome Improves Prioritization and Interpretation of Non-Coding Variants. (2026).

25. Jaganathan, K. et al. Predicting splicing from primary sequence with deep learning. Cell 176, 535–548.e24 (2019).

26. Avsec, Ž., et al. Advancing regulatory variant effect prediction with AlphaGenome. Nature 649, 1206–1218 (2026).

27. Avsec, Ž., et al. Effective gene expression prediction from sequence by integrating long-range interactions. Nat. Methods 18, 1196–1203 (2021).

28. Linder, J., Srivastava, D., Yuan, H., Agarwal, V. & Kelley, D. R. Predicting RNA-seq coverage from DNA sequence as a unifying model of gene regulation. Nat. Genet. 57, 949–961 (2025).

29. Kelley, D. R., Yuan, H., Huang, X. & Linder, J. Cerberus: bidirectional state space blocks improve accuracy and efficiency of regulatory sequence models. bioRxiv 2026.10.02.756377 (2026) doi:10.64898/2026.10.02.756377.

30. Gayoso, A. et al. AlphaGenome 2 predicts regulatory activity and variant effects across cell states. bioRxiv 2026.11.11.765857 (2026) doi:10.64898/2026.11.11.765857.

31. Hingerl, J. C. et al. scooby: modeling multimodal genomic profiles from DNA sequence at single-cell resolution. Nat. Methods 22, 2275–2285 (2025).

32. Boshar, S. et al. A multispecies foundation model for genome function prediction, gene annotation and sequence design. bioRxiv 2025.12.22.695963 (2026) doi:10.64898/2025.12.22.695963.

33. Lal, A. et al. Decoding sequence determinants of gene expression in diverse cellular and disease states. Nat. Methods 23, 1138–1151 (2026).

34. Karollus, A., Mauermeier, T. & Gagneur, J. Current sequence-based models capture gene expression determinants in promoters but mostly ignore distal enhancers. Genome Biol. 24, 56 (2023).

35. Martyn, G. E. et al. Rewriting regulatory DNA to dissect and reprogram gene expression. Cell 188, 3349–3366.e23 (2025).

36. ENCODE Project Consortium et al. Expanded encyclopaedias of DNA elements in the human and mouse genomes. Nature 583, 699–710 (2020).

37. Cai, X. S. et al. Systematic mapping of enhancers, silencers, and topological elements with prime editing deletion screens. bioRxiv 2026.10.08.756856 (2026) doi:10.64898/2026.10.08.756856.

38. Drusinsky, S. & Pollard, K. S. Causal variant underestimation is a major overlooked driver of sequence-to-function model underperformance. bioRxiv 2026.09.08.750172 (2026) doi:10.64898/2026.09.08.750172.

39. ENCODE Project Consortium. An integrated encyclopedia of DNA elements in the human genome. Nature 489, 57–74 (2012).

40. IGVF Consortium. Deciphering the impact of genomic variation on function. Nature 633, 47–57 (2024).

41. Gasperini, M. et al. A genome-wide framework for mapping gene regulation via cellular genetic screens. Cell 176, 377–390.e19 (2019).

42. Ray, J. et al. An unbiased survey of distal element-gene regulatory interactions with direct-capture targeted Perturb-seq. bioRxiv 2025.09.16.676677 (2025) doi:10.1101/2025.09.16.676677.

43. Schraivogel, D. et al. Targeted Perturb-seq enables genome-scale genetic screens in single cells. Nat. Methods 17, 629–635 (2020).

44. AlphaGenome PyTorch. (Github).

45. Baskerville. (Github).

46. Lin, L. I. A concordance correlation coefficient to evaluate reproducibility. Biometrics 45, 255–268 (1989).

47. Avsec, Ž., et al. Base-resolution models of transcription-factor binding reveal soft motif syntax. Nat. Genet. 53, 354–366 (2021).

48. Mostafavi, S., Tu, X., Spiro, A. & Chikina, M. A modality gap in personal-genome prediction by sequence-to-function models. bioRxiv 2026.02.01.702969 (2026) doi:10.64898/2026.02.01.702969.

49. Huang, Z., Huang, R. & Han, J. Response representation shapes AlphaGenome enhancer-gene prediction in human astrocytes. bioRxiv 2026.08.14.744988 (2026) doi:10.64898/2026.08.14.744988.

50. Sreenivasan, V. K. A., Aksu, E. D. & Spielmann, M. Systematic promoter perturbation reveals limitations of AlphaGenome gene expression predictions. bioRxiv 2026.11.06.764851 (2026) doi:10.64898/2026.11.06.764851.

51. Frankish, A. et al. GENCODE: reference annotation for the human and mouse genomes in 2023. Nucleic Acids Res. 51, D942–D949 (2023).

52. Cochran, K. et al. Dissecting the cis-regulatory syntax of transcription initiation with deep learning. bioRxiv 2024.05.28.596138 (2024) doi:10.1101/2024.05.28.596138.

53. Hansen, K. L. et al. Synergy between regulatory elements can render cohesin dispensable for distal enhancer function. Science 391, eadt4221 (2026).

